# RNA-templated gene synthesis converges on membrane depolarization for antiviral defense

**DOI:** 10.64898/2026.12.18.775384

**Authors:** Murat Buyukyoruk, Royce A. Wilkinson, Timothy Scott, Shishir Pandey, Gavin Jones, Tyler K. Nygaard, Steven Deluca, Blake Wiedenheft

## Abstract

Defense-associated reverse transcriptase 2 (DRT2) uses rolling-circle reverse transcription to synthesize protein-coding genes from a non-coding RNA template, revealing a new layer of genome coding capacity. While this mechanism explains how genomes generate protein-coding genes that are absent from chromosomal DNA, how the resulting Nearly Endless ORFs (NEOs) protect cells from phage remained unknown. Here, we develop a clade-aware discovery strategy that identifies nearly 2,000 NEOs spanning 22 bacterial phyla and defines the architectural principles governing RNA-templated gene synthesis. Despite extraordinary sequence diversity, 29 representative NEOs from across the phylogeny uniformly arrest growth and rapidly kill *E. coli*, suggesting that they target a conserved physiological vulnerability. Analysis of the *Klebsiella pneumoniae* NEO reveals a transmembrane-dependent mechanism that couples membrane localization and depolarization to nucleotide triphosphate depletion and cell death, and is required for phage defense. Together, these findings reveal that RNA-templated gene synthesis generates phylogenetically diverse membrane-active effectors that converge on a conserved mechanism of antiviral defense.

## INTRODUCTION

The ongoing conflict between mobile genetic elements (MGEs) and their cellular hosts has profoundly influenced genome evolution.^1–4^ Constant infection, integration, and recombination accelerate genetic diversification, while simultaneously imposing selective pressures that foster the evolution of cellular defense.^1,3–7^ In this enduring arms race, the line between aggressor and defender is often blurred and genes that once fueled parasitism are routinely co-opted for protection.^4,6,8–10^ As a result, MGEs have not only sculpted genome structure but have also supplied much of the molecular innovation that underpins immunity across all domains of life.^1,4,10–12^

Reverse transcriptases (RTs) exemplify this evolutionary duality. First recognized as enzymes that enable retroviral replication, RTs are not confined to viruses.^13–18^ In bacteria, RTs occur within retroelements such as Group II introns and in diverse defense systems that protect against phage infection.^19–34^ Retrons, for example, pair an RT with a non-coding RNA (ncRNA) and a toxin to trigger an abortive infection,^20,21,26,29,35–43^ whereas Defense-associated Reverse Transcriptases (DRTs), rely on a broader repertoire of RT activities that extend beyond classical RNA-templated DNA polymerization.^31–34,44–46^ Recent work on the DRT2 family, consisting of an RT and a ncRNA, revealed an especially unconventional strategy (**Figure 1A, Supplemental Figure S1**).^32,33^ DRT2 binds to a non-coding RNA (now called neoRNA) and performs rolling-circle reverse transcription (RCRT) on a short RNA template flanked by characteristic template-switching motifs. The resulting concatenated complementary DNA (ccDNA) places −35 and −10 promoter elements at an optimal spacing for transcription, and encodes a start codon and Shine-Dalgarno sequence.^32,33^ Second-strand synthesis converts these products to double-stranded DNA (dsDNA), which is transcribed into a nearly endless open reading frame (NEO) that lacks in-frame stop codons. Translation of NEO arrests growth of the host cell and blocks phage propagation, revealing a novel mechanism of RNA-templated, *de novo* genes synthesis that expands the coding capacity of genomes.^32,33^

**Figure 1.**
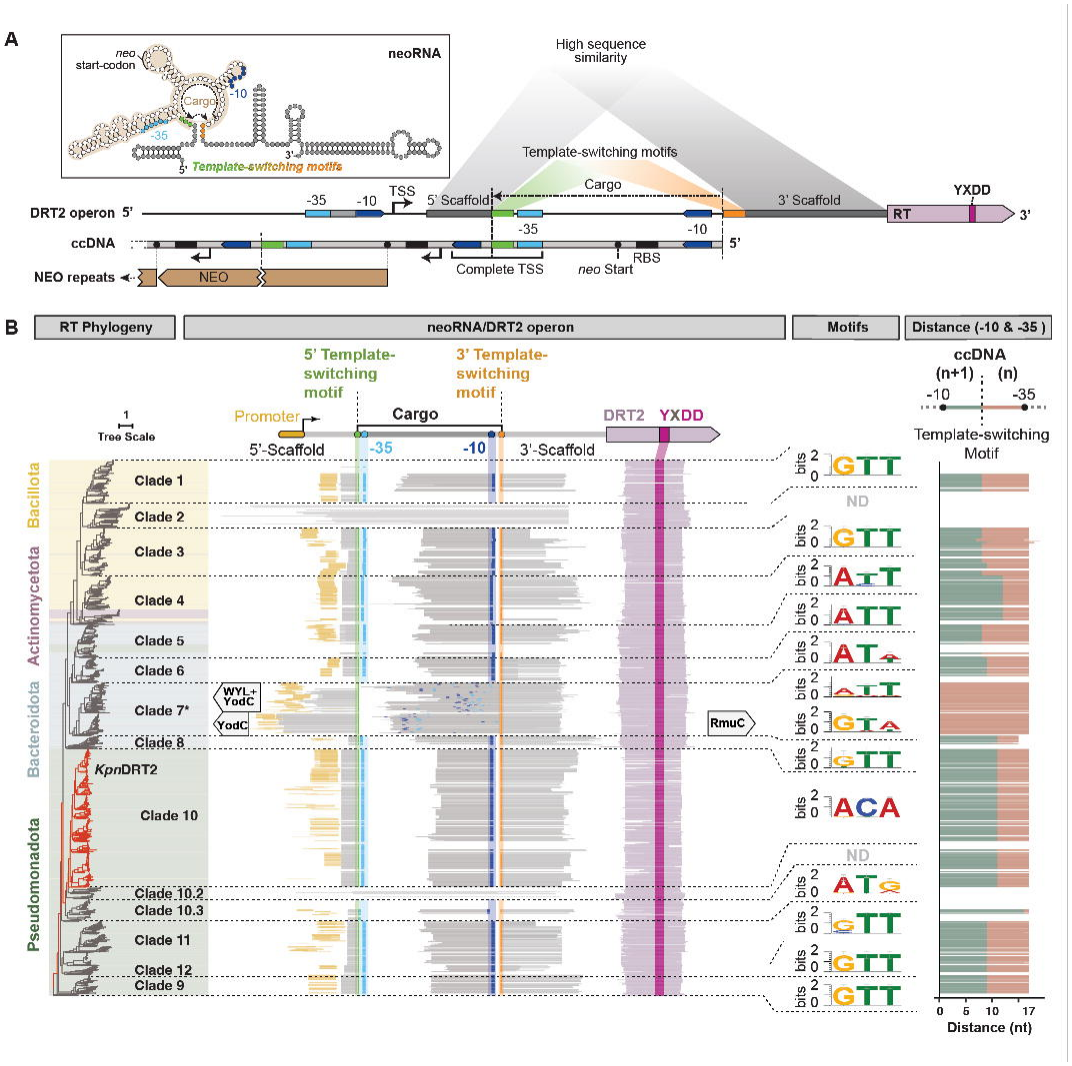
Clade-aware identification of template-switching motifs and prediction of NEO-encoding templates. **(A)** Schematic of neoRNA architecture and the DRT2 operon. RT active-site residues (YXDD) are highlighted in dark purple. The neoRNA encodes the template for rolling-circle reverse transcription (RCRT), generating concatenated cDNA (ccDNA) via template switching. After phage infection, second-strand synthesis produces an extrachromosomal DNA encoding a nearly endless open reading frame (NEO) with embedded −10/−35 promoter elements, start codons, and no stop codons in each repeat. **(B) Left:** Maximum-likelihood phylogeny of non-redundant DRT2 homologs (n = 3,012) reveals 12 well-supported clades distributed across 22 bacterial phyla, with most members found in *Bacillota*, *Actinomycetota*, *Bacteroidota*, and *Pseudomonadota*. The RT active-site YXDD motif is shown in dark purple. Previously characterized DRT2 from *Klebsiella pneumoniae* (*Kpn*DRT2) and related clade 10 RTs are highlighted in red. **Middle:** Motif discovery using MEME (Multiple Em for Motif Elicitation) identified an upstream promotor (yellow), conserved 5′ and 3′ scaffold regions (gray), clade-specific template-switching motifs (green and orange), and the −35/−10 promoter elements (light and dark blue). Position weight matrices (PWMs) highlight the clade-specific template-switching motifs. **Right:** Distribution of −35/−10 promoter spacing in predicted three-repeat ccDNAs shows that the canonical 17nt spacing is conserved in most systems. neoRNA signature predictions were not recovered for clade 2 or subclade 10.2 due to high sequence diversity and limited non-redundant sampling. Clade 7 includes associated genes (WYL-domain YodC, YodC, and RmuC, gray arrows). Unlike other clades, clade 7 neoRNAs retain an intact chromosomal promoter.

Despite these advances, at least two major questions remain. First, how broadly has RNA-templated gene synthesis diversified, and what sequence features govern NEO synthesis? Second, how do these newly synthesized proteins protect cells from phage? Here, we address these gaps by developing a clade-aware computational pipeline that reveals conserved scaffold signatures, template-switching motifs, and promoter configurations, and accurately predicts regions of the RNA that serve as templates across the DRT2 phylogeny. This approach reveals previously undetected NEO diversity and rationalizes how subtle, clade-specific variations in the template-switching motifs maintains optimal promoter spacing in concatenated cDNA. We then test predicted NEOs from across the phylogenetic spectrum, identify a conserved transmembrane segment and a shared physiological outcome that explains NEO-mediated defense. Together, these findings define the molecular rules governing RNA-templated gene synthesis and explain how this unusual mode of gene generation enables antiviral defense.

## RESULTS

### Identification of clade-specific motifs that define NEO-encoding neoRNAs

Accurate identification of the neoRNA templates that encode NEO proteins is essential for understanding how RNA-templated gene synthesis has diversified across the DRT2 family. Unlike conventional protein-coding genes, NEO proteins are encoded by sequences that are absent from chromosomal DNA and therefore cannot be identified using standard gene-prediction algorithms. The remarkable sequence divergence among DRT2 systems has further limited confident prediction of neoRNA architectures across the broader phylogeny.

To address this challenge, we developed a clade-aware discovery strategy that combines phylogenetic classification with clade-specific motif discovery to identify neoRNA architectures. Using a profile Hidden Markov Model (HMM) built from 1,002 previously identified DRT2 reverse transcriptases (RTs),^31,32^ we searched 56,450 complete genomes and metagenomes, identifying 3,012 DRT2 loci spanning 22 bacterial phyla (**Supplemental Data S1**). Phylogenetic analysis resolved these systems into 12 well-supported clades (**Figure 1B**).

To identify the sequence features that govern NEO synthesis, we extracted the genomic region upstream of each RT, removed redundant sequences, and performed motif discovery independently within each clade. Using the *Klebsiella pneumoniae* DRT2 (*Kpn*DRT2) system (clade 10) as a reference, we identified conserved scaffold elements, template-switching motifs, and promoter elements required for rolling-circle reverse transcription and NEO expression (**Figure 1B; Supplemental Figure S2**). Extending this analysis across the remaining clades uncovered distinct, clade-specific template-switching motifs, including GTT, ATT, GTA, and ATG, that preserve the promoter architecture required for NEO expression following concatenated cDNA synthesis.

These clade-specific architectural signatures enabled confident prediction of 1,978 NEO-encoding neoRNAs across 11 of the 12 major DRT2 clades, more than doubling the number of confidently predicted NEOs (**Supplemental Data S2; Supplemental Figure S3A**). The remaining loci lacked sufficient sequence information or conserved template-switching motifs for confident neoRNA prediction, primarily because of incomplete metagenomic assemblies or limited representation within small clades. Despite extensive sequence divergence, all major DRT2 clades preserve the core architectural features required for RNA-templated gene synthesis, indicating that DRT2 has diversified through clade-specific sequence solutions rather than fundamentally different designs. These predictions enabled experimental comparisons of NEO proteins from across the DRT2 family, revealing how highly divergent proteins converge on a conserved antiviral mechanism.

Clade 7 exhibited a distinct architectural organization. In these systems, RTs are associated with either YodC/RmuC or WYL-YodC loci (**Figure 1B**),^31^ each with characteristic template-switching motifs and an internal promoter positioned within the predicted template (**Supplemental Figure S2**). Unlike other DRT2 clades, the promoter is already intact within the template sequence and is retained following rolling-circle reverse transcription, indicating that clade 7 uses a distinct architectural solution for NEO expression.

To determine whether these predicted architectures preserve promoter function, we reconstructed three-repeat concatenated cDNAs *in silico* and measured the spacing between the predicted −35 and −10 promoter elements. In 96.6% of reconstructed products, promoter spacing was maintained at the canonical 17 nucleotides expected for efficient σ-factor recognition (**Figure 1B**). Clade 8 was the sole exception, exhibiting a reproducible 15-nucleotide spacing that suggests an alternative promoter architecture.

Together, these analyses show that diverse DRT2 systems achieve the same mechanism of RNA-templated gene synthesis through distinct clade-specific sequence solutions.

### Predicting NEO sequences from neoRNA template sequences

To define the diversity and coding potential of DRT2 encoded proteins, we analyzed 1,978 computationally predicted neoRNA template sequences. Template lengths ranged from 90 to 240 nucleotides, and 94.7% (n = 1,873) were divisible by three (**Figure 1B; Supplemental Figure S3B**). Of these, 93.7% (n = 1,856) lacked an in-frame stop codon, far exceeding the frequency expected by chance for sequences of comparable length. The striking depletion of in-frame stop codons indicates that neoRNA templates are under strong evolutionary constraint to encode continuous proteins rather than arbitrary nucleotide sequences, providing independent support for our computational prediction of neoRNA templates.

One notable exception was a small subset of *Kpn*DRT2-like systems from *Pseudomonas spp.* (clade 10; n = 75), which are predicted to undergo template switching that introduces a two-nucleotide offset at each cDNA junction, thereby shifting the translational reading frame (**Supplemental Figure S3 and S4**). As previously noted by Tang *et al.,*^32^ this architecture introduces an in-frame stop codon after each repeat. These observations suggest that these systems encode short, single-repeat peptides rather than repetitive NEO proteins.

To compare the evolutionary relationships among predicted NEOs, we generated synthetic three-repeat ccDNA concatemers from each predicted template sequence and translated them to produce 1,856 NEO proteins suitable for comparative analysis (**Supplemental Figure S5**). Three-repeat constructs were selected to standardize sequence length across short, highly variable peptides and to improve sequence alignments. While NEOs associated with RT clades 1, 5, 6, 9, 10, and 12 generally clustered with their corresponding RTs, those associated with clades 3, 4, 7, 8, and 11 were distributed across multiple branches, indicating that NEO sequence diversification does not strictly follow RT phylogeny (**Supplemental Figure S6**). A Uniform Manifold Approximation and Projection (UMAP) of pairwise sequence distances reinforced this observation: RTs formed well-separated clade-specific clusters, whereas their cognate NEOs occupied more intermixed and overlapping regions of sequence space (**Supplemental Figure S7**). Despite the extensive diversification of NEO proteins, the neoRNA scaffold and template-switching motifs remained highly conserved within each RT clade, consistent with RTs recognizing conserved RNA features rather than the proteins ultimately encoded by those templates.

We next asked whether predicted protein structures might reveal a unifying feature among these otherwise diverse proteins. We generated AlphaFold2^47^ and AlphaFold3^48^ models using multiple input strategies, including different repeat lengths. While many individual models received moderate confidence scores (pLDDT), predicted folds frequently changed with repeat number and algorithm, precluding confident structural interpretation (**Supplemental Figure S5; Supplemental Data S3**). Thus, structure-prediction methods failed to inform a compelling mechanistic hypothesis.

### NEO expression triggers growth arrest

To determine whether computationally predicted NEOs share the growth-arrest phenotype previously reported for *Kpn*NEO,^32,33^ we synthesized and expressed 29 representative NEOs spanning 11 of 12 DRT2 clades (**Supplemental Figure S8**). Candidates were selected to maximize sequence diversity while sampling multiple representatives from each clade and across distinct bacterial phyla. Each construct initially contained three tandem NEO repeats, codon optimized for *E. coli* and expressed from an arabinose-inducible promoter (**Supplemental Data S4**).

Of the 29 designed constructs, 19 were successfully cloned as three-repeat variants, whereas 10 failed because of apparent toxicity during cloning. Reducing the number of tandem repeats rescued six constructs as two-repeat variants, while the remaining four could only be cloned as single-repeat peptides, suggesting that repeat number influences NEO toxicity during plasmid propagation. We evaluated each construct using liquid-culture growth assays and serial-dilution plating assays (**Figure 2; Supplemental Figures S9-S10**). Regardless of repeat number, induction of each NEO resulted in rapid growth arrest and a marked reduction in plating efficiency. Even single-repeat NEOs retained potent growth-arrest activity, indicating that extensive concatemerization enhances, but is not required for NEO function.

**Figure 2.**
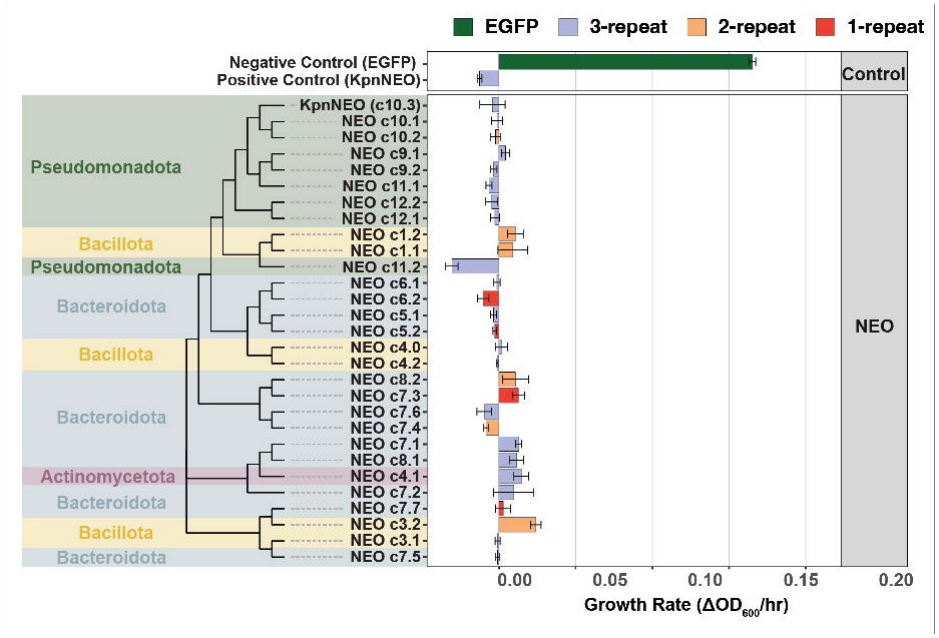
Diverse NEO proteins from across the DRT2 phylogeny consistently trigger growth arrest in *E. coli*. **(A) Left**: Representative NEO candidates from each DRT2 clade were selected for expression in *E. coli*. Candidates were tested with 3 (purple)-, 2 (orange)-, or 1 (red)-repeats (**Supplemental Data S4**). **Middle:** NEOs were cloned and expressed under an arabinose-inducible promoter (0.02% arabinose). Growth rates (**Supplemental Figure S8**) were quantified by exponential-phase slope (ΔOD_600_/hr). Error bars represent standard error of the mean (SEM) of six biological replicates. All 29 NEOs caused marked growth arrest demonstrating a conserved growth-inhibitory activity across the phylogeny.

The existence of naturally occurring single-repeat NEO proteins provided an independent opportunity to test this conclusion (**Supplemental Figures S3-S4**).^32,33^ We synthesized two native peptides from the small subset of *Pseudomonas* DRT2 systems predicted to terminate translation after a single NEO repeat and expressed them under the same inducible conditions used for the synthetic NEO constructs. Both proteins triggered growth arrest and reduced plating efficiency comparable to multi-repeat NEOs, demonstrating that a single NEO repeat is sufficient for activity (**Supplemental Figures S4, S10-S11**).

Together, these experiments demonstrate that computationally predicted NEOs from across the DRT2 phylogeny converge on a common growth-arrest phenotype despite their extraordinary sequence diversity and distribution across diverse bacterial phyla including both Gram-positive and Gram-negative organisms. This functional conservation validates our motif-based discovery strategy and establishes NEOs as a broadly conserved family of toxic effectors. However, the remarkable phenotypic convergence of proteins with little detectable sequence similarity raised an important mechanistic question: how do these diverse effectors produce the same cellular phenotype?

### NEOs elicit a conserved membrane stress response

To identify the cellular pathway underlying NEO-mediated growth-arrest, we first asked whether NEOs directly inhibit gene expression. We used an *in vitro* transcription-translation (TXTL) assay in which luciferase production served as a real-time reporter of transcriptional and translational activity (**Supplemental Figure S12A**). NEO-containing reactions produced luciferase with kinetics similar to luciferase-only and luciferase+EGFP controls, whereas erythromycin abolished reporter activity. These results indicate that NEOs do not directly inhibit transcription or translation.

To determine whether phylogenetically diverse NEOs perturb a common cellular pathway, we performed RNA-seq on *E. coli* expressing *Kpn*NEO or representative NEOs from clades 3, 4, and 7. Despite extensive sequence divergence, these proteins elicited remarkably similar transcriptional responses, with enrichment of membrane-associated functional categories across all four NEOs (**Figure 3A; Supplemental Figure S12B-D; Supplemental Data S5**). Across the four datasets, 41 genes were strongly induced (log₂ fold change >2), including 17 encoding inner membrane or periplasmic proteins. Notably, 16 of these genes overlap with those induced by the Ibs (Induction Brings Stasis) family of small membrane toxins,^49^ further implicating membrane perturbation as a shared consequence of NEO expression. Genes involved in envelope stress (cpxP), oxidative stress (soxS), fatty acid metabolism (fadB), and electron transport (sdhC) were likewise among the most highly induced (**Figure 3A**). Targeted metabolomics provided an independent line of evidence supporting this model. Among the largest metabolic changes following NEO expression was depletion of agmatine (**Supplemental Figure S12E; Supplemental Data S6**), a precursor of the polyamine putrescine, whose biosynthetic enzyme SpeB^50^ was also transcriptionally upregulated. Together, transcriptomic and metabolomic responses converged on a common model in which phylogenetically diverse NEOs disrupt bacterial membrane homeostasis.

**Figure 3.**
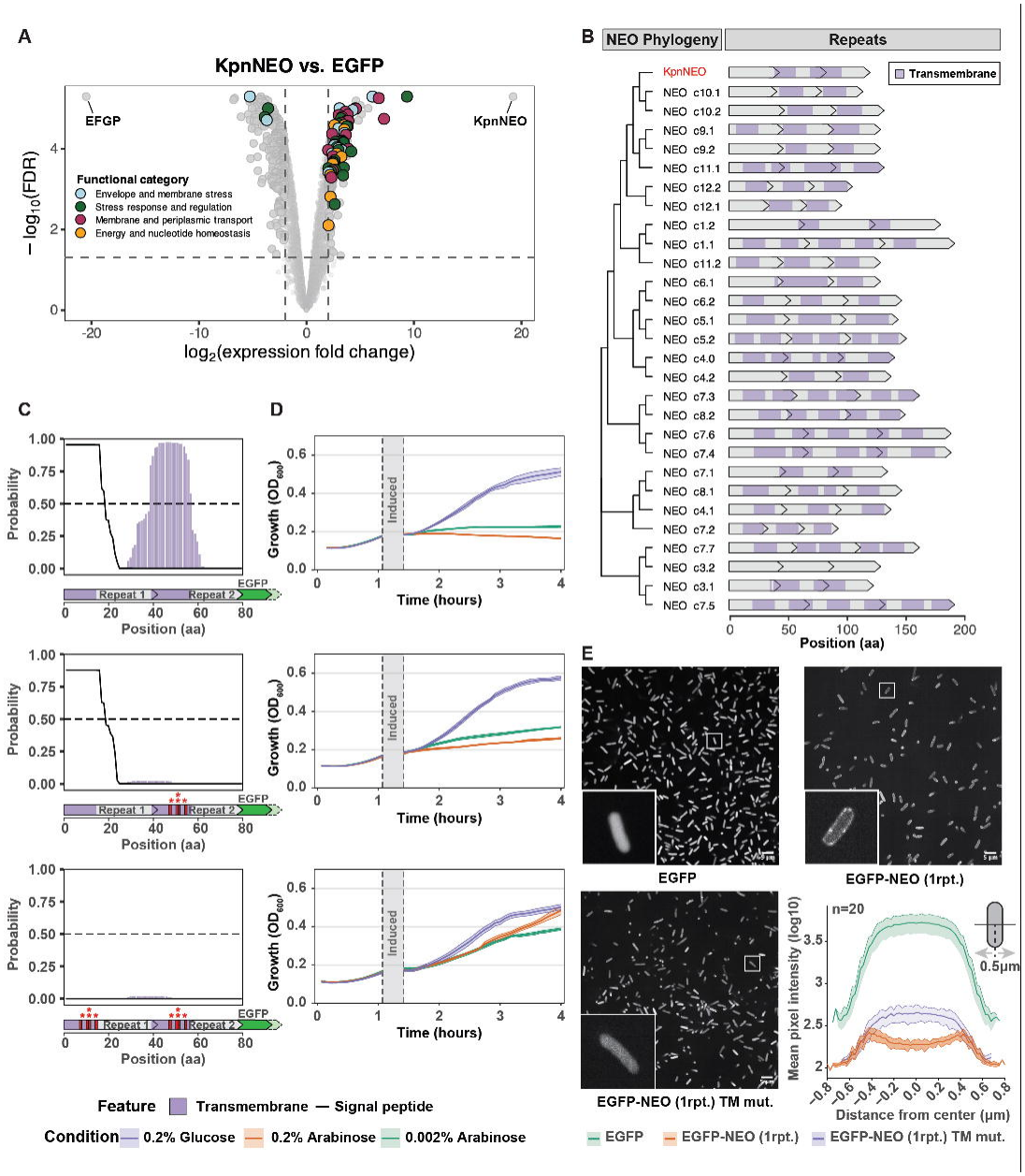
Diverse NEO proteins converge on a membrane-associated mechanism. **(A)** RNA-seq of *E. coli* MG1655 cells expressing *Kpn*NEOs compared with EGFP controls (n = 3 biological replicates). Volcano plots show log₂ fold-change and -log_10_(FDR); dashed lines indicate significance thresholds (|log_2_FC| = 2; FDR = 0.05). Colored dots denote membrane-associated transporters and envelope-stress genes. **(B)** Transmembrane-domain predictions for three-repeat NEO sequences. Predicted TM domains with >50% probability are shown in purple (**Supplemental Figure S14**). TM segments were detected in 28 of 29 NEOs; only NEO c3.2 fell below the prediction threshold. **(C-D)** A two-repeat *Kpn*NEO was fused in-frame to EGFP at the C-terminal end. TM mutants (L7N, V10N, V11N, I14N) ameliorate the growth-arrest phenotype. Comparable results were obtained with additional N- and C-terminal EGFP fusions containing one or two-repeat containing NEO peptides (**Supplemental Figure S18**). Shaded area denotes standard error of the mean (SEM). **(E)** Live-cell fluorescence microscopy of *E. coli* MG1655 cells expressing EGFP (control), single-repeat *Kpn*NEO-EGFP, or TM-disrupted mutant of a single-repeat *Kpn*NEO-EGFP. Wild-type NEO-EGFP accumulates at the periphery, consistent with membrane association, whereas EGFP and the TM mutant show diffuse cytosolic signal. **Right,** fluorescence across the short cell axis (n=20 cells). Wild-type NEO-EGFP is enriched at the periphery, whereas EGFP and the TM-mutant fusion proteins show a plateau-like cytosolic profile. Shaded area denotes standard error of the mean (SEM).

### Conserved transmembrane helices link diverse NEOs to membrane perturbation

These observations prompted us to ask whether phylogenetically diverse NEOs share a conserved structural feature associated with membrane perturbation. Because repeat architecture confounded transmembrane (TM) domain prediction by DeepTMHMM^51^ (**Supplemental Figure S13**), we analyzed NEO repeat units using TMHMM v2.0^52^, DAS^53^, and Phobius^54^. Remarkably, despite their extraordinary sequence diversity, 28 out of the 29 experimentally characterized NEOs contained a predicted transmembrane domain (**Figure 3B; Supplemental Figure S14**), identifying membrane association as a conserved feature of the NEO family. Only a single NEO (NEO c3.2) failed to demonstrate a significant predicted TM region, with a prediction probability of less than 50%.

To determine whether the predicted transmembrane segment contributes to NEO activity, we disrupted the hydrophobic face of the *Kpn*NEO transmembrane region by introducing four polar substitutions (L7N, V10N, V11N, and I14N) (**Figure 3C, Supplemental Figure S15-S16**). These mutations markedly reduced the toxicity of both one- and two-repeat NEO constructs, demonstrating that the predicted transmembrane region is required for efficient growth arrest (**Figure 3D; Supplemental Figure S17A**).

### NEO proteins localize to the bacterial membrane

The transmembrane domain and its requirement for growth arrest suggested that NEO proteins act directly at the bacterial membrane. To test this hypothesis, we fused EGFP to the N-terminus of a single-repeat *Kpn*NEO and visualized protein localization by live-cell fluorescence microscopy. Importantly, the EGFP-NEO fusion retained robust growth-inhibitory activity (**Supplemental Figure S17B**), indicating that membrane localization could be examined without disrupting NEO function.

Following induction, EGFP alone exhibited diffuse fluorescence throughout the cytoplasm, whereas EGFP-NEO formed discrete peripheral foci distributed around the cell envelope (**Figure 3E; Supplemental Movie S1, Supplemental Figure S18**). In contrast, disruption of the predicted transmembrane domain abolished this peripheral localization, producing diffuse fluorescence similar to the EGFP control. Quantification of fluorescence intensity across the short axis of individual cells confirmed strong peripheral enrichment of wild-type NEO that was absent in both the TM mutant and EGFP control (**Figure 3E**). Together, these findings demonstrate that the conserved transmembrane segment mediates membrane localization.

### Membrane-localized NEOs disrupt membrane potential

The conserved transmembrane domain, its requirement for growth arrest, and membrane localization suggested that NEO proteins directly perturb the bacterial membrane. To determine whether membrane localization disrupts membrane potential (Δψ), we monitored Δψ in live cells using the carbocyanine dye DiOC₂(3) and flow cytometry. Cells expressing wild-type *Kpn*NEO underwent a rapid shift toward green fluorescence, indicative of membrane depolarization, whereas glucose-repressed cells, the TM mutant, and a non-fluorescent EGFP control (dEGFP Y66A) maintained membrane polarization comparable to untreated controls (**Figure 4A; Supplemental Figure S19**). These results demonstrate that membrane depolarization depends on the transmembrane domain.

**Figure 4.**
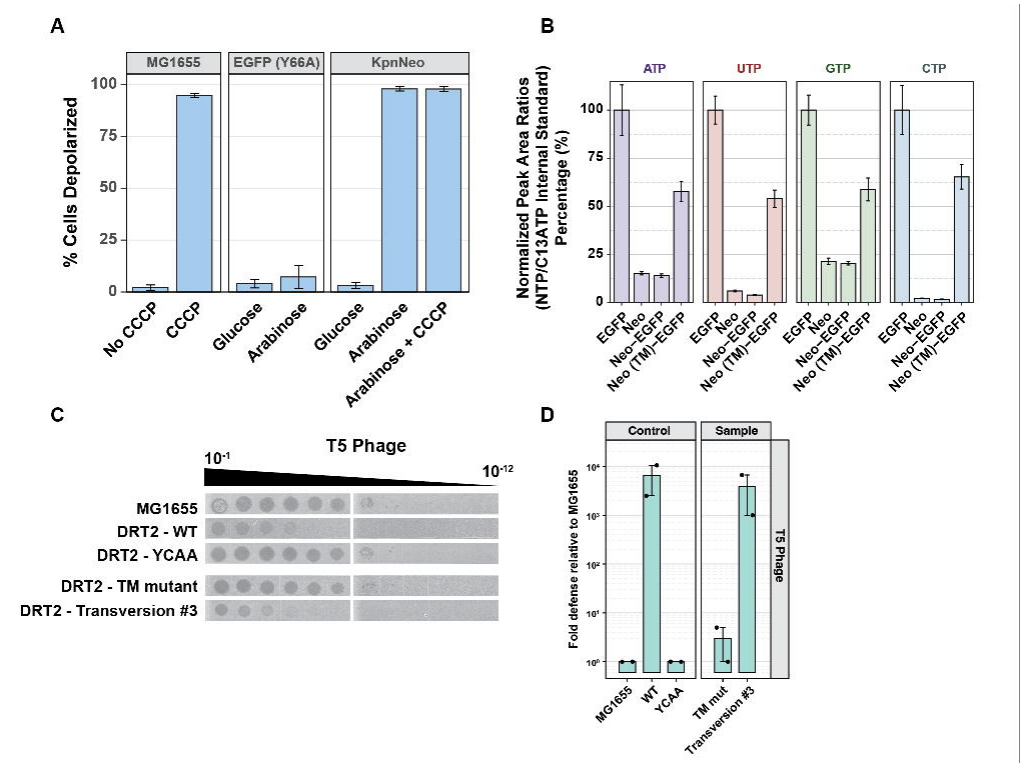
NEO-mediated membrane depolarization is required for antiviral defense. **(A)** Membrane depolarization measured by DiOC₂(3) staining. Wild-type NEO induced widespread membrane depolarization comparable to CCCP, whereas glucose-repressed NEO, the TM mutant, and the non-fluorescent EGFP control remained polarized. Error bars denote standard error of the mean (SEM) of biological replicates (n = 3) **(B)** Intracellular ATP, UTP, GTP, and CTP measured by mass spectrometry following expression of EGFP, NEO, NEO-EGFP, or the TM-mutant NEO-EGFP variant. Peak areas were normalized to the ^13^C-ATP internal standard and expressed relative to the EGFP control. NEO and NEO-EGFP depleted all four nucleotide triphosphate s, whereas the TM-mutant partially preserved nucleotide levels. Error bars denote standard error of the mean (SEM) of biological replicates. **(C)** Serial dilution plaque assays measuring susceptibility of *E. coli* MG1655 expressing wild-type *Kpn*DRT2 or the indicated ncRNA variants challenged with T5 phage. The YCAA mutant and transversion mutant #3 from Wilkinson *et al.* served as loss-of-function and defense-proficient controls, respectively. neoRNA with TM mutant demonstrated ∼4-fold less defense compared to wildtype neoRNA. **(D)** Quantification of T5 defense relative to MG1655. Wild-type *Kpn*DRT2 and transversion mutant #3 provided strong protection, whereas the disruption of the NEO transmembrane region substantially impaired protection. Error bars denote standard error of the mean (SEM) of biological replicates (n = 2).

Because dissipation of membrane potential is expected to impair ATP synthesis, we next quantified intracellular ATP using a luciferase-based assay. NEO induction resulted in a rapid decline in ATP that closely paralleled membrane depolarization (**Supplemental Figure S20**). Targeted metabolomics independently confirmed depletion of ATP together with the other ribonucleotide triphosphates (ATP, GTP, CTP, and UTP) (**Figure 4B; Supplemental Figure S21, Supplemental Data S7**). Consistent with its partial growth phenotype, the TM mutant partially preserved nucleotide triphosphate pools relative to wild-type NEO, although ATP and the other NTPs remained reduced compared to the EGFP control. These findings indicate that TM-dependent membrane depolarization is accompanied by rapid depletion of cellular nucleotide triphosphates.

To determine whether membrane depolarization is required for antiviral defense, we introduced the TM-disrupting mutations into the native *Klebsiella pneumoniae* DRT2 locus and challenged cells with phage T5 (**Figure 4C,D, Supplemental Figure S22A, Supplemental Data S4**). TM mutations substantially impaired phage defense. PCR analysis confirmed that the TM mutations did not impair rolling-circle reverse transcription or ccDNA synthesis, demonstrating that loss of defense results from disruption of NEO function rather than defects in RNA-templated gene synthesis (**Supplemental Figure S22B**).

Together, these findings demonstrate that NEO proteins function as membrane-localized effectors whose transmembrane helices are required for membrane depolarization, ATP depletion, growth arrest, and phage defense. Although the molecular mechanism by which NEOs dissipate membrane potential remains to be determined, these results establish membrane perturbation as the conserved antiviral strategy of the DRT2 system.

## DISCUSSION

The evolutionary interplay between mobile genetic elements and host defense systems has repeatedly generated molecular innovations that reshape genomes and diversify immune strategies. Here, we show that DRT2 systems encode a far broader repertoire of Nearly Endless ORFs (NEOs) than previously appreciated. By combining phylogenetic classification with clade-specific motif analyses, we identified the sequence features that govern rolling-circle reverse transcription and more than doubled the number of confidently predicted NEOs. Although individual DRT2 clades have evolved distinct sequence solutions, they preserve the same underlying mechanism for RNA-templated gene synthesis. These findings expand the known diversity of DRT2 systems and provide a basis for identifying additional NEOs.

The expanded NEO repertoire revealed that sequence diversification does not preclude functional convergence. Despite extraordinary sequence diversity, every representative NEO tested arrested bacterial growth, and representative NEOs contained a predicted transmembrane domain. Mechanistic studies of *Kpn*NEO showed that this conserved phenotype results from transmembrane-dependent membrane localization, membrane depolarization, and depletion of cellular nucleotide triphosphates (**Figure 5**). Together, these findings show that DRT2 systems encode highly diverse effectors that converge on a common mechanism of membrane depolarization.

**Figure 5.**
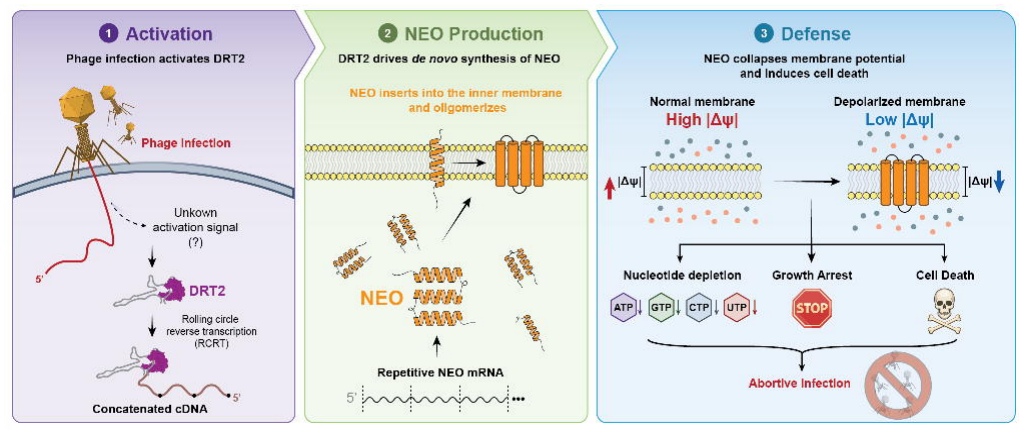
Model for NEO-mediated growth arrest. Following phage infection, DRT2 reverse-transcribes neoRNA to produce concatenated cDNA, enabling NEO expression. NEO localizes to the bacterial membrane, where it likely forms heterogeneous oligomeric assemblies that collapse membrane potential (Δψ), resulting in rapid NTP depletion, induction of envelope-stress pathways (e.g., soxS, cpxP), altered polyamine metabolism, cell death, and abortive infection.

The repeated emergence of membrane depolarization among otherwise unrelated NEO proteins highlights the bacterial membrane as a particularly effective target for antiviral defense. Unlike pathways that depend on specific host proteins, disruption of membrane potential rapidly arrests ATP synthesis and other energy-dependent processes required for both bacterial growth and phage replication. Because the bacterial membrane is universally required for cellular viability, it represents a robust target for abortive infection systems. Our findings suggest that DRT2 has repeatedly evolved distinct peptide sequences that converge on this same physiological vulnerability.

One of the more surprising findings of this work is that RNA-templated gene synthesis repeatedly gives rise to proteins that share almost no detectable sequence similarity yet converge on the same antiviral function. This observation suggests that DRT2 systems are not conserving specific effector sequences but rather preserving the capacity to generate proteins that satisfy a common functional constraint. Such flexibility could provide a selective advantage during the continual evolutionary conflict between bacteria and phages by allowing extensive diversification of effector sequence without altering the underlying mechanism of defense.

This convergence places DRT2 within a growing class of bacterial immune systems that target the cell envelope as a means of aborting phage infection. Although these systems differ in ancestry and molecular mechanism, they repeatedly converge on membrane disruption or membrane depolarization, including CRISPR-associated effectors such as Csx28,^55^ CBASS effectors such as Cap15,^56^ bacterial gasdermins,^57^ Panoptes,^58,59^ type I toxin-antitoxin peptides such as Ibs,^49^ and phage lysis proteins.^60^ Together, these examples illustrate that the bacterial membrane represents a recurring vulnerability exploited by diverse antiviral defense systems.

Rather than serving solely as a transient intermediate between DNA and protein, neoRNA encodes protein sequences that are absent from chromosomal DNA and are translated only after rolling-circle reverse transcription generates concatemeric cDNA. In this way, RNA-templated gene synthesis transiently expands genome coding capacity without permanently altering the chromosome. Whether DRT2 is unique in this regard remains unknown. However, as additional RNA-templated systems are discovered, genomes may prove to contain a far richer repertoire of conditionally encoded proteins than is currently recognized.

Our findings therefore extend beyond the discovery of a new phage-defense mechanism. They reveal RNA-templated gene synthesis as a previously unrecognized strategy for generating protein diversity during host-virus conflict, illustrating how reverse transcriptases can transiently expand genome coding capacity and repeatedly give rise to new antiviral effectors without altering chromosomal DNA.

## METHODS

### Building a database of DRT2 homologs

A total of 56,450 bacterial genomes and metagenomes were downloaded from the NCBI Assembly database (accessed on June 5^th^, 2024). All sequences were then used to predict 6-frame ORFs using default parameters of PRODIGAL v2.6.3.^61^ DRT2 homologs were identified using the HMMER v3.2.1^62^ with the custom HMM generated with previously reported DRT2 homologs, which resulted in 3,012 high-confidence DRT2 predictions from 2,950 sequences. Predicted NEO sequences were then aligned with MAFFT,^63^ and a NEO phylogeny is generated with FastTree.^64^ Trees were visualized in RStudio by overlaying the data of motif distances using ggtree.^65^

### Identification of host-taxonomy

Taxonomizr v0.5.3^66^ was used to identify the taxonomy of downloaded genomes that containing DRT2 homologs. Taxonomy information was used to assign kingdom and phylum to each genome. Taxonomic information for the DRT2 homologs identified from plasmids was assigned by linking the plasmid accession number to the corresponding host genome accession number.

### Identification of conserved DNA motifs in neoRNAs of DRT2 homologs

One kilobase sequences upstream of DRT2 homologs were extracted with a custom script and divided into subsets according to DRT2 phylogeny (i.e., clade 1 through 12) (n=12 subsets). From each subset, a non-redundant list of upstream sequences was generated using CD-HIT v4.8.1^67^ with 60% similarity cutoff. This cutoff was empirically determined through an iterative process designed to optimize motif identification. Motif discovery was performed for each subset using a local copy of Multiple Em for Motif Elicitation (MEME).^68^ The following parameters were used: *“meme -mod anr -nmotifs 20 -minw 6 -maxw 40 -allw -objfun se -maxiter 1000 -shuf 2 -nostatus -bfile background_file -hsfrac cutoff_value*. The *background_file* is generated via the first-order Markov model with the following command: *fasta-get-markov -dna -nostatus -nosummary -m 1”*. The *cutoff_value* for hsfrac was set to 0.75, unless it was determined otherwise by MEME due to the low number of sequences available in the queried subset.

Predicted neoRNA motifs were then used to identify 5’ and 3’ template-switching motifs, −10/−35 promoter elements, and neoRNA scaffolds. We incorporated a motif picking optimization step to ensure that the −10 and −35 promoter elements from concatemer cDNA products are ∼17nt apart. Promoter sequences were predicted from cDNA concatemers using the “*De novo* DNA -Promoter calculator” tool.^69^ A local copy of Find Individual Motif Occurences (FIMO) v5.0.5^70^ was used to identify significant matches of each curated PWM in all redundant neoRNA regions of DRT2 homologs.

Complete set of motifs identified in 1,978 homologs. Most unresolved loci lacked sufficient upstream sequence because of incomplete metagenomic assemblies (n = 467) or lacked confidently identifiable template-switching motifs (n = 567), preventing accurate assignment of neoRNA boundaries. Only two small groups (clade 2 and subclade 10.2) remained insufficiently represented to support robust motif prediction.

### Prediction of NEO homologs from DRT2 neoRNAs and structural predictions

Identified 5’ and 3’ template-switching motif coordinates were used to extract predicted template regions of neoRNAs. Each cDNA template was then used to generate concatenated cDNA (ccDNA) sequences to ensure a prediction of NEO sequence with 3 repeats. ORFfinder^71^ was used to predict ORFs without stop codons, resulting in identification of 1,856 NEO sequences. Predicted NEO sequences were then aligned with MAFFT,^63^ and a NEO phylogeny was generated with FastTree.^64^ Trees were visualized in RStudio by overlaying the data of motif distances using ggtree.^65^

### Liquid culture growth rates

Cultures of NEO and control plasmids in MG1655 cells were grown overnight at 37°C in LB with 100 µg/mL ampicillin and 0.2% glucose while shaking at 250 rpm. Cultures were diluted 40-fold in LB/ampicillin/0.2% glucose and grown with shaking at 37°C for one hour. Cells were pelleted (3k × g, 3 minutes) and resuspended in fresh LB/ampicillin without glucose on ice. Cultures were diluted to OD_600_ = 0.1 and 180 µL/well were added to 96-well flat-bottomed culture dishes. Growth curves were recorded on a BioTek Epoch2 microplate reader (Agilent). After one hour, the plate was removed onto ice and 20 µL of 10X ‘inducers’ (2% glucose in LB/ampicillin or 2% or 0.02% arabinose in LB/ampicillin) were added to duplicate wells and the plate returned to the microplate reader for continued growth. Growth rates were calculated over the linear range of each curve after glucose or arabinose was added.

### Solid media efficiency of plating

The pelleted and resuspended cells in LB/ampicillin without glucose from the liquid culture growth rate assays were diluted with 10-fold serial dilutions from 10^-1^ to 10^-8^ and 5 µL each were plated on LB/ampicillin plates with either 0.2% glucose or 0.2% arabinose and grown overnight at 37°C. Impact of NEO expression was quantified by plotting the colony forming units (CFU) of cultures grown in the presence of arabinose divided by the CFUs when NEO expression is repressed by glucose.

### Determination of ATP concentration in cultures

Cultures of NEO and control plasmids (EGFP and MS2-L) in MG1655 cells were grown overnight at 37°C in LB with 100 µg/mL ampicillin and 0.2% glucose while shaking at 250 rpm. Cultures were diluted 40-fold in LB/ampicillin/0.2% glucose and grown with shaking at 37°C for one hour. Cells were pelleted (3k × g, 3 minutes) and resuspended in fresh LB/ampicillin without glucose on ice. Cultures were diluted to OD_600_ = 0.1 and shaken at 37°C. At each time point, 100 µL of culture was removed to a 96-well plate for OD_600_ measurement and stored on ice for the ATP assay. ATP levels were measured with the BacTiter-Glo™ luciferase-based assay (Promega) according to the manufacturer’s instructions. Briefly, 25 µL of each culture was mixed with 25 BacTiter-Glo™ reagent in a white, opaque, 384-well plate. Luminescence was measured on a BioTek Cytation 5 Cell Imaging Multimode Reader (Agilent). Peak luminescence values, observed about 15 minutes after starting the reaction, were used for graphing ATP levels (luminescence).

### Measuring Neo-expression impact on in vitro transcription and translation

Linear PCR products of NEO, EGFP, and luciferase with T7 promoter sites were used as templates for transcription and translation using the PURExpress® In Vitro Protein Synthesis kit (NEB). Reactions were set up on ice according to the manufacturer’s instructions with the addition of PierceTM d-luciferin (ThermoFisher Scientific) for measuring luciferase activity. Reactions were mixed by pipetting and then split to triplicate wells (5µL/well) in a white, opaque, 384-well plate. Transcription and translation of the luciferase reporter gene was measured as luminescence on a BioTek Cytation 5 Cell Imaging Multimode Reader (Agilent).

### EGFP-Neo localization microscopy

Cultures of EGFP-NEO and control plasmids in MG1655 cells were grown overnight at 22°C in LB with 100 µg/mL ampicillin and 0.2% glucose while shaking at 250 rpm. Cultures were diluted 40-fold in 2 mL LB/ampicillin without glucose and grown with shaking at 22°C to OD_600_ = 0.3-0.4. Cultures were induced with 0.2% arabinose and incubated an additional 2 hours at 22°C to increase proper protein-folding and minimize apparent inclusion body formation. Cultures were centrifuged (3000×g for 3 minutes at RT) and resuspended in 20 µL RT 1X PBS and 10µL were spotted on poly-L-lysine treated coverslips. Imaging was performed using an inverted spinning-disc confocal microscope built by 3i. The system included a Zeis 63×1.4 NA Plan-Apochromat objective, Yokogawa CSU-W1 SORA confocal head, 2.8× magnification changer, 100mW laser (40% power: 488 nm), and a Hamamatsu Orca-Fusion BT camera (37 nm pixels). A piezo stage was used to acquire 15 z planes/sample with a step size of 0.14 μm. Acquired images were analyzed using Fiji. For presentation, only one z plane was used. For quantifying the fluorescence signal across the short axis of the cells, the z-stack was adjusted to the approximate center of each cell and the data from the plot profile feature of a bisecting line was exported for analysis.

### Measurement of membrane potential disruption

Cultures of NEO and a non-fluorescent EGFP (Y66A) in MG1655 cells were grown overnight at 37°C in LB with 100 µg/mL ampicillin and 0.2% glucose while shaking at 250 rpm. Cultures were diluted 40-fold in LB/ampicillin and grown with shaking at 37°C for one hour. Glucose or arabinose (0.2% final) were added to cultures for repression or expression of protein for 30 minutes at 37°C. The Invitrogen BacLight™ Bacterial Membrane Potential Kit (ThermoFisher Scientific) was used according to the manufacturer’s instruction. Briefly, 10-20 µL of culture were diluted in 1X PBS with the reporter dye DiOC2(3) in the presence or absence of the proton ionophore, CCCP. The levels of red and green fluorescence were measured on a BioRad ZE5TM Cell Analyzer. Data was analyzed using FlowJoTM 10.10 (Becton Dickinson & Co.).

### Total RNA isolation for transcriptomic analysis

Cultures of NEO and control plasmids in MG1655 cells were grown overnight at 37°C in LB with 100 µg/mL ampicillin and 0.2% glucose while shaking at 250 rpm. Cultures were diluted 40-fold in LB/ampicillin/0.2% glucose (3 mL final) and grown with shaking at 37°C to OD_600_ = 0.4-0.5. Cells were pelleted (3k × g, 3 minutes) and resuspended in fresh, pre-warmed, LB/ampicillin/0.2% arabinose and incubated with shaking, at 37°C for 30 minutes Cells were pelleted (3k × g, 3 minutes, 4°C), and resuspended in 500 µL cold trizol and vortexed 10 sec. Cells were incubated in trizol 5 minutes at 65°C before adding 100µL chloroform and vortexing again for 10 sec. The cells were allowed to sit at room temperature for 5 more minutes before centrifugation (12,000×g, 10 minutes, 4°C) to separate the organic and aqueous layers. The upper aqueous layer was transferred to a new tube, and one volume of 100% ethanol was added. Total RNA was isolated using the Monarch® Total RNA Miniprep Kit (NEB) according to the manufacturer’s instructions.

### Transcriptomic data analysis

RNA-seq reads were aligned to the reference *Escherichia coli* MG1655 genome (GenBank: GCA_000005845.2), mapped to genomic features, and counted using Rsubread package v1.28.1.^72^ In NEO/EGFP expression assays, the empty plasmid sequence (pBAD) was concatenated with MG1655 genome and treated as a single genomic feature. Count tables produced with Rsubread were normalized and tested for differential expression using edgeR v3.34.1.^73^ Genes with ≥twofold expression change and a false discovery rate (FDR) below 0.05 were considered significantly differential. RNA-seq analysis results were plotted with ggplot2 and pheatmap packages in R.

### Metabolomics

Cultures of NEO and control plasmids in MG1655 cells were grown overnight at 37°C in LB with 100 µg/mL ampicillin and 0.2% glucose while shaking at 250 rpm. Cultures were diluted 40-fold in LB/ampicillin/0.2% glucose and grown with shaking at 37°C for one hour. Cells were pelleted (3k × g, 3 minutes) and resuspended in fresh LB/ampicillin without glucose on ice. Cultures were diluted to OD_600_ = 0.1 and shaken at 37°C to OD_600_ = 0.4-0.5. Cultures were induced with 0.2% arabinose and shaken at 37°C for 10 minutes. Cells were pelleted (3k × g, 3 minutes, 4°C), washed with ice-cold 1X PBS, and centrifuged again. Cell pellets were snap frozen in liquid nitrogen and stored at −80°C.

Samples were resuspended in 300 µL of ice-cold ddH2O and 0.1% NH_4_OH prior to being sonicated on ice with a probe sonicator on medium power for 30 seconds. A process blank (Pb) was created at this time containing only 300 µL of ice-cold ddH_2_O and 0.1% NH_4_OH and was carried through the extraction. Next, 700 µL of ice-cold 1:1 acetonitrile(ACN):MeOH containing 0.1% NH_4_OH, 300 nM carnitine-D9, and 250 nM uniformly labeled amino acid standards was added to each sample. Samples were vortexed for 30 seconds and allowed to passively mix for one hour at −20°C. The samples were centrifuged at 20,000 rcf for 10 minutes at 4°C. The supernatant was transferred to new autosampler vials and dried under N_2_. Immediately prior to analysis, samples were reconstituted with 80% ACN containing 0.1% NH_4_OH. A QC sample was prepared by combining equal parts of all samples.

### Targeted Mass Spectrometry

Samples were randomized prior to analysis. A SCIEX 6500 (AB SCIEX LLC, Fragham, MA, USA) coupled to an Agilent 1290 Infinity II HPLC system in positive-ionization mode was used for analysis. Separation was achieved using a Waters BEH zhilic 2.1 x 100 mm column (Waters Corporation, Milford, MA, USA) with Phenomenex Krudkatcher Ultra (Phenomenex, Torrence, CA, USA). Buffers consisted of 99% ACN with 5% ddH2O (buffer B) and 5% 25 mM ammonium carbonate in ddH_2_O (buffer A). An initial concentration of 99% buffer B was decreased to 85% over 2 minutes, then further decreased to 75%, and 60% over 3 minute intervals. Next, buffer B was decreased to 40% and held for one minute. Then Buffer B was decreased to 1% and held for one minute. Eluents were returned to initial conditions over 0.1 minute, and the system was allowed to equilibrate for 5 minutes between runs. Mass spectrometry analysis was performed by multiple reaction monitoring (MRM). Data was collected using SCIEX OS. Chromatogram integration was performed using SCIEX Analytics. This data was transferred to an Excel spread sheet (Microsoft, Redmond WA). Statistical analysis was performed using Microsoft Excel Data Analysis add-in. Metabolite identity was established using a combination of an in-house metabolite library developed using pure purchased standards and the human metabolite data base (hmdb.ca).

### Nucleotide triphosphate quantification by mass spectrometry

Cultures of Neo and control plasmids in MG1655 cells were grown overnight at 37°C in LB with 100 µg/mL ampicillin and 0.2% glucose while shaking at 250 rpm. Cultures were diluted 40-fold in LB/ampicillin/0.2% glucose and grown with shaking at 37°C for one hour. Cells were pelleted (3k × g, 3 min.) and resuspended in fresh LB/ampicillin without glucose on ice. Cultures were diluted to OD_600_ = 0.1 (t=-60 min.) and incubated, shaken, at 37°C. Samples were removed for measuring OD_600_ at indicated time points. Cultures were induced with 0.2% arabinose and incubated at 37°C, shaken, for 15 min. Cells were pelleted (3k × g, 5 min., 4°C), washed with ice-cold 1X PBS, and centrifuged again. Cell pellets were snap frozen in liquid nitrogen and stored at −80°C. Three biological replicate experiments were run independently.

Nucleotides were extracted according to the method of Rabinowitz & Kimball.^74^ Immediately after removing samples from −80°C, the cell pellets were resuspended in ice-cold 40:40:20 methanol:acetonitrile:water + 0.1M formic acid. Samples were lysed with a Qsonica cuphorn sonicator (50% amplitude, 15 sec. on/15 sec. off for 6 min.). Samples were clarified (25k ×g, 10 min. at 4°C) before aliquoting and snap freezing in liquid nitrogen.

Nucleotide triphosphates were quantified on a Waters Xevo-XS 1 Triple Quadrupole Mass Spectrometer with a Hypercarb 2.1×50 Porous Graphitic Carbon HPLC Column using 5mM ammonium acetate in water and 0.1% ammonium hydroxide in acetonitrile. Quadruplicate injections of each sample were analyzed, and nucleotide triphosphate concentrations were reported relative to a spiked ATP-^13^C_10_ control.

## RESOURCE AVAILABILITY

### Lead Contact

Requests for further information and resources should be directed to and will be fulfilled by the lead contact, Blake Wiedenheft

### Data and code availability

All data needed to evaluate the conclusions of the paper are present in the manuscript and the Supplemental materials. Raw data, along with custom Python and R code used for data processing, analysis, and figure generation, are available on GitHub at https://github.com/WiedenheftLab.

## ACKNOWLEDGMENTS

We thank S. Sternberg and S. Tang for comments, suggestions, and critical feedback. Metabolomics analysis was performed at the Metabolomics Core Facility at the University of Utah. Mass spectrometry equipment was obtained through NCRR Shared Instrumentation Grants 1S10OD016232-01, 1S10OD018210-01A1, and 1S10OD021505-01. Cellular analysis support was provided by the Cellular Analysis Core (RRID:SCR_026328 and P20GM162003), made possible by the USDA, NIH, the MSU Office of Research and Economic Development, and the USDA NIFA equipment award 2023-70410-41180.

We acknowledge the School of Pharmacy’s Mass Spectrometry Center at the University of Washington for providing the mass spectrometry analysis. We thank Dale Whittington for his assistance with sample preparation and data analysis.

Research in the Wiedenheft laboratory is supported by the National Institutes of Health (R35GM134867), the M. J. Murdock Charitable Trust, and the Montana Agricultural Experimental Station. B.W. is the Winifred Asbjornson Plant Sciences Endowed Chair.

## AUTHOR CONTRIBUTIONS

M.B., R.W., and B.W. conceived and designed the research. M.B., R.W., T.K.N., T.S., G.J., and S.D. performed the experiments and prepared the figures. All authors contributed to data analysis and interpretation. M.B., R.W., and B.W. wrote the manuscript. All authors reviewed and edited the final draft.

## REFERENCES

1. Koonin, E.V., Makarova, K.S., Wolf, Y.I., and Krupovic, M. (2020). Evolutionary entanglement of mobile genetic elements and host defence systems: guns for hire. Nat Rev Genet 21, 119–131. 10.1038/s41576-019-0172-9.

2. Niault, T., van Houte, S., Westra, E., and Swarts, D.C. (2025). Evolution and ecology of anti-defence systems in phages and plasmids. Curr Biol 35, R32–R44. 10.1016/j.cub.2024.11.033.

3. Koonin, E.V., Makarova, K.S., and Wolf, Y.I. (2017). Evolutionary Genomics of Defense Systems in Archaea and Bacteria. Annu Rev Microbiol 71, 233–261. 10.1146/annurev-micro-090816-093830.

4. Benler, S., and Koonin, E.V. (2022). Recruitment of Mobile Genetic Elements for Diverse Cellular Functions in Prokaryotes. Front Mol Biosci 9, 821197. 10.3389/fmolb.2022.821197.

5. Koonin, E.V., and Makarova, K.S. (2017). Mobile Genetic Elements and Evolution of CRISPR-Cas Systems: All the Way There and Back. Genome Biol Evol 9, 2812–2825. 10.1093/gbe/evx192.

6. Rocha, E.P.C., and Bikard, D. (2022). Microbial defenses against mobile genetic elements and viruses: Who defends whom from what? PLoS Biol 20, e3001514. 10.1371/journal.pbio.3001514.

7. Bernheim, A., and Sorek, R. (2020). The pan-immune system of bacteria: antiviral defence as a community resource. Nat Rev Microbiol 18, 113–119. 10.1038/s41579-019-0278-2.

8. Koonin, E.V. (2016). Viruses and mobile elements as drivers of evolutionary transitions. Philos T R Soc B 371. 10.1098/rstb.2015.0442.

9. Koonin, E.V., and Makarova, K.S. (2024). CRISPR in mobile genetic elements: counter-defense, inter-element competition and RNA-guided transposition. BMC Biol 22, 295. 10.1186/s12915-024-02090-x.

10. Beamud, B., Benz, F., and Bikard, D. (2024). Going viral: The role of mobile genetic elements in bacterial immunity. Cell Host Microbe 32, 804–819. 10.1016/j.chom.2024.05.017.

11. Koonin, E.V., and Krupovic, M. (2015). Evolution of adaptive immunity from transposable elements combined with innate immune systems. Nat Rev Genet 16, 184–192. 10.1038/nrg3859.

12. Broecker, F., and Moelling, K. (2019). Evolution of Immune Systems From Viruses and Transposable Elements. Front Microbiol 10, 51. 10.3389/fmicb.2019.00051.

13. Baltimore, D. (1970). RNA-dependent DNA polymerase in virions of RNA tumour viruses. Nature 226, 1209–1211. 10.1038/2261209a0.

14. Temin, H.M., and Mizutani, S. (1970). RNA-dependent DNA polymerase in virions of Rous sarcoma virus. Nature 226, 1211–1213. 10.1038/2261211a0.

15. Bonnell, E., Pasquier, E., and Wellinger, R.J. (2021). Telomere Replication: Solving Multiple End Replication Problems. Front Cell Dev Biol 9, 668171. 10.3389/fcell.2021.668171.

16. Lee, Y., and Rio, D.C. (2015). Mechanisms and Regulation of Alternative Pre-mRNA Splicing. Annu Rev Biochem 84, 291–323. 10.1146/annurev-biochem-060614-034316.

17. Osterhage, J.L., and Friedman, K.L. (2009). Chromosome end maintenance by telomerase. J Biol Chem 284, 16061–16065. 10.1074/jbc.R900011200.

18. Finnegan, D.J. (2012). Retrotransposons. Curr Biol 22, R432–437. 10.1016/j.cub.2012.04.025.

19. Lambowitz, A.M., and Zimmerly, S. (2011). Group II introns: mobile ribozymes that invade DNA. Cold Spring Harb Perspect Biol 3, a003616. 10.1101/cshperspect.a003616.

20. Temin, H.M. (1989). Reverse transcriptases. Retrons in bacteria. Nature 339, 254–255. 10.1038/339254a0.

21. Toro, N., and Nisa-Martinez, R. (2014). Comprehensive phylogenetic analysis of bacterial reverse transcriptases. PLoS One 9, e114083. 10.1371/journal.pone.0114083.

22. Zimmerly, S., and Semper, C. (2015). Evolution of group II introns. Mob DNA 6, 7. 10.1186/s13100-015-0037-5.

23. Doulatov, S., Hodes, A., Dai, L., Mandhana, N., Liu, M., Deora, R., Simons, R.W., Zimmerly, S., and Miller, J.F. (2004). Tropism switching in Bordetella bacteriophage defines a family of diversity-generating retroelements. Nature 431, 476–481. 10.1038/nature02833.

24. Georjon, H., and Bernheim, A. (2023). The highly diverse antiphage defence systems of bacteria. Nat Rev Microbiol 21, 686–700. 10.1038/s41579-023-00934-x.

25. Guo, H., Arambula, D., Ghosh, P., and Miller, J.F. (2014). Diversity-generating Retroelements in Phage and Bacterial Genomes. Microbiol Spectr 2. 10.1128/microbiolspec.MDNA3-0029-2014.

26. Millman, A., Bernheim, A., Stokar-Avihail, A., Fedorenko, T., Voichek, M., Leavitt, A., Oppenheimer-Shaanan, Y., and Sorek, R. (2020). Bacterial Retrons Function In Anti-Phage Defense. Cell 183, 1551–1561 e1512. 10.1016/j.cell.2020.09.065.

27. Robart, A.R., and Zimmerly, S. (2005). Group II intron retroelements: function and diversity. Cytogenet Genome Res 110, 589–597. 10.1159/000084992.

28. Silas, S., Mohr, G., Sidote, D.J., Markham, L.M., Sanchez-Amat, A., Bhaya, D., Lambowitz, A.M., and Fire, A.Z. (2016). Direct CRISPR spacer acquisition from RNA by a natural reverse transcriptase-Cas1 fusion protein. Science 351, aad4234. 10.1126/science.aad4234.

29. Zimmerly, S., and Wu, L. (2015). An Unexplored Diversity of Reverse Transcriptases in Bacteria. Microbiol Spectr 3, MDNA3-0058-2014. 10.1128/microbiolspec.MDNA3-0058-2014.

30. Wang, C., Villion, M., Semper, C., Coros, C., Moineau, S., and Zimmerly, S. (2011). A reverse transcriptase-related protein mediates phage resistance and polymerizes untemplated DNA in vitro. Nucleic Acids Res 39, 7620–7629. 10.1093/nar/gkr397.

31. Mestre, M.R., Gao, L.A., Shah, S.A., Lopez-Beltran, A., Gonzalez-Delgado, A., Martinez-Abarca, F., Iranzo, J., Redrejo-Rodriguez, M., Zhang, F., and Toro, N. (2022). UG/Abi: a highly diverse family of prokaryotic reverse transcriptases associated with defense functions. Nucleic Acids Res 50, 6084–6101. 10.1093/nar/gkac467.

32. Tang, S., Conte, V., Zhang, D.J., Zedaveinyte, R., Lampe, G.D., Wiegand, T., Tang, L.C., Wang, M., Walker, M.W.G., George, J.T., et al. (2024). De novo gene synthesis by an antiviral reverse transcriptase. Science 386, eadq0876. 10.1126/science.adq0876.

33. Wilkinson, M.E., Li, D., Gao, A., Macrae, R.K., and Zhang, F. (2024). Phage-triggered reverse transcription assembles a toxic repetitive gene from a noncoding RNA. Science 386, eadq3977. 10.1126/science.adq3977.

34. Tang, S., Zedaveinyte, R., Burman, N., Pandey, S., Ramirez, J.L., Kulber, L.M., Wiegand, T., Wilkinson, R.A., Ma, Y., Zhang, D.J., et al. (2025). Protein-primed homopolymer synthesis by an antiviral reverse transcriptase. Nature 643, 1352–1362. 10.1038/s41586-025-09179-5.

35. Gao, L., Altae-Tran, H., Bohning, F., Makarova, K.S., Segel, M., Schmid-Burgk, J.L., Koob, J., Wolf, Y.I., Koonin, E.V., and Zhang, F. (2020). Diverse enzymatic activities mediate antiviral immunity in prokaryotes. Science 369, 1077–1084. 10.1126/science.aba0372.

36. George, J.T., Burman, N., Wilkinson, R.A., de Silva, S., McKelvey-Pham, Q., Buyukyoruk, M., Dale, A., Landman, H., Graham, A.B., DeLuca, S.Z., and Wiedenheft, B. (2025). Structural basis of antiphage defence by an ATPase-associated reverse transcriptase. Nat Commun 16, 8459. 10.1038/s41467-025-63285-6.

37. Carabias, A., Camara-Wilpert, S., Mestre, M.R., López-Méndez, B., Hendriks, I.A., Zhao, R.L., Pape, T., Fuglsang, A., Luk, S.H.C., Nielsen, M.L., et al. (2024). Retron-Eco1 assembles NAD plus -hydrolyzing filaments that provide immunity against bacteriophages. Mol Cell 84. 10.1016/j.molcel.2024.05.001.

38. Wang, Y., Guan, Z., Wang, C., Nie, Y., Chen, Y., Qian, Z., Cui, Y., Xu, H., Wang, Q., Zhao, F., et al. (2022). Cryo-EM structures of Escherichia coli Ec86 retron complexes reveal architecture and defence mechanism. Nat Microbiol 7, 1480–1489. 10.1038/s41564-022-01197-7.

39. Hayashi, Y., Mitsuda, Y., Chihara, K., Yoneyama, K., Ishikawa, J., Hiraizumi, M., Hashino, M., Horiba, K., Yamashita, K., Kiga, K., and Nishimasu, H. (2026). Structural mechanism of the type IX Retron-Kva2 anti-phage defense system. bioRxiv, 2026.2007.2014.738597. 10.64898/2026.07.14.738597.

40. Hibshman, G.N., Wang, L., MacRae, N., Zhang, K., Florez, A., Shipman, S.L., and Nogales, E. (2026). Higher-order assembly of a type IX retron enables exploitation for designer antimicrobials. bioRxiv, 2026.2007.2011.737809. 10.64898/2026.07.11.737809.

41. Carabias, A., Zhao, R., Garcia-Martin, R., Ardid-Muñoz, N., Rodríguez Mestre, M., Li, H., Kühn, J.A., Klas, J.M., Camara-Wilpert, S., Zhang, D., et al. (2026). A DNA-scaffolded Retron Ring Mediates Antiphage Immunity. bioRxiv, 2026.2007.2014.737667. 10.64898/2026.07.14.737667.

42. Wang, B., Hoffman, R.D., Hou, Y.M., and Li, H. (2026). Structural basis for retron co-option of anti-phage ATPase-nuclease. Nat Struct Mol Biol 33, 53–62. 10.1038/s41594-025-01702-6.

43. Jasnauskaite, M., Juozapaitis, J., Liegute, T., Grigaitis, R., Skorupskaite, A., Steinchen, W., Miksys, A., Truncaite, L., Kazlauskaite, K., Torres Jimenez, M.F., et al. (2026). Author Correction: Structure and mechanism of antiphage retron Eco2. Nat Struct Mol Biol 33, 725. 10.1038/s41594-026-01775-x.

44. Bouchard, J.D., and Moineau, S. (2004). Lactococcal phage genes involved in sensitivity to AbiK and their relation to single-strand annealing proteins. J Bacteriol 186, 3649–3652. 10.1128/JB.186.11.3649-3652.2004.

45. Gapinska, M., Zajko, W., Skowronek, K., Figiel, M., Krawczyk, P.S., Egorov, A.A., Dziembowski, A., Johansson, M.J.O., and Nowotny, M. (2024). Structure-functional characterization of Lactococcus AbiA phage defense system. Nucleic Acids Res 52, 4723–4738. 10.1093/nar/gkae230.

46. Figiel, M., Gapinska, M., Czarnocki-Cieciura, M., Zajko, W., Sroka, M., Skowronek, K., and Nowotny, M. (2022). Mechanism of protein-primed template-independent DNA synthesis by Abi polymerases. Nucleic Acids Res 50, 10026–10040. 10.1093/nar/gkac772.

47. Jumper, J., Evans, R., Pritzel, A., Green, T., Figurnov, M., Ronneberger, O., Tunyasuvunakool, K., Bates, R., Zidek, A., Potapenko, A., et al. (2021). Highly accurate protein structure prediction with AlphaFold. Nature 596, 583–589. 10.1038/s41586-021-03819-2.

48. Abramson, J., Adler, J., Dunger, J., Evans, R., Green, T., Pritzel, A., Ronneberger, O., Willmore, L., Ballard, A.J., Bambrick, J., et al. (2024). Accurate structure prediction of biomolecular interactions with AlphaFold 3. Nature 630, 493–500. 10.1038/s41586-024-07487-w.

49. Fozo, E.M., Kawano, M., Fontaine, F., Kaya, Y., Mendieta, K.S., Jones, K.L., Ocampo, A., Rudd, K.E., and Storz, G. (2008). Repression of small toxic protein synthesis by the Sib and OhsC small RNAs. Mol Microbiol 70, 1076–1093. 10.1111/j.1365-2958.2008.06394.x.

50. Johnson, L., Mulcahy, H., Kanevets, U., Shi, Y., and Lewenza, S. (2012). Surface-localized spermidine protects the Pseudomonas aeruginosa outer membrane from antibiotic treatment and oxidative stress. J Bacteriol 194, 813–826. 10.1128/JB.05230-11.

51. Hallgren, J., Tsirigos, K.D., Pedersen, M.D., Almagro Armenteros, J.J., Marcatili, P., Nielsen, H., Krogh, A., and Winther, O. (2022). DeepTMHMM predicts alpha and beta transmembrane proteins using deep neural networks. bioRxiv, 2022.2004.2008.487609. 10.1101/2022.04.08.487609.

52. Krogh, A., Larsson, B., von Heijne, G., and Sonnhammer, E.L. (2001). Predicting transmembrane protein topology with a hidden Markov model: application to complete genomes. J Mol Biol 305, 567–580. 10.1006/jmbi.2000.4315.

53. Cserzo, M., Wallin, E., Simon, I., von Heijne, G., and Elofsson, A. (1997). Prediction of transmembrane alpha-helices in prokaryotic membrane proteins: the dense alignment surface method. Protein Eng 10, 673–676. 10.1093/protein/10.6.673.

54. Käll, L., Krogh, A., and Sonnhammer, E.L.L. (2005). An HMM posterior decoder for sequence feature prediction that includes homology information. Bioinformatics 21, I251–I257. 10.1093/bioinformatics/bti1014.

55. VanderWal, A.R., Park, J.U., Polevoda, B., Nicosia, J.K., Vargas, A.M.M., Kellogg, E.H., and O’Connell, M.R. (2023). Csx28 is a membrane pore that enhances CRISPR-Cas13b-dependent antiphage defense. Science 380, 410–415. 10.1126/science.abm1184.

56. Duncan-Lowey, B., McNamara-Bordewick, N.K., Tal, N., Sorek, R., and Kranzusch, P.J. (2021). Effector-mediated membrane disruption controls cell death in CBASS antiphage defense. Mol Cell 81, 5039–5051 e5035. 10.1016/j.molcel.2021.10.020.

57. Johnson, A.G., Wein, T., Mayer, M.L., Duncan-Lowey, B., Yirmiya, E., Oppenheimer-Shaanan, Y., Amitai, G., Sorek, R., and Kranzusch, P.J. (2022). Bacterial gasdermins reveal an ancient mechanism of cell death. Science 375, 221–225. 10.1126/science.abj8432.

58. Doherty, E.E., Adler, B.A., Yoon, P.H., Hsieh, K., Loi, K., Armbruster, E.G., Lahiri, A., Bolling, C.S., Wilcox, X.E., Akkati, A., et al. (2025). A miniature CRISPR-Cas10 enzyme confers immunity by inhibitory signalling. Nature. 10.1038/s41586-025-09569-9.

59. Sullivan, A.E., Nabhani, A., Izrailevsky, D.S., Schinkel, K., Hoffman, C.R.K., Robbins, L.K., Nagy, T.A., Duncan, M.L., Ledvina, H.E., Erbse, A.H., et al. (2025). The Panoptes system uses decoy cyclic nucleotides to defend against phage. Nature. 10.1038/s41586-025-09557-z.

60. Goessens, W.H., Driessen, A.J., Wilschut, J., and van Duin, J. (1988). A synthetic peptide corresponding to the C-terminal 25 residues of phage MS2 coded lysis protein dissipates the protonmotive force in Escherichia coli membrane vesicles by generating hydrophilic pores. EMBO J 7, 867–873. 10.1002/j.1460-2075.1988.tb02886.x.

61. Hyatt, D., Chen, G.L., Locascio, P.F., Land, M.L., Larimer, F.W., and Hauser, L.J. (2010). Prodigal: prokaryotic gene recognition and translation initiation site identification. BMC Bioinformatics 11, 119. 10.1186/1471-2105-11-119.

62. Prakash, A., Jeffryes, M., Bateman, A., and Finn, R.D. (2017). The HMMER Web Server for Protein Sequence Similarity Search. Curr Protoc Bioinformatics 60, 3 15 11–13 15 23. 10.1002/cpbi.40.

63. Katoh, K., and Standley, D.M. (2014). MAFFT: iterative refinement and additional methods. Methods Mol Biol 1079, 131–146. 10.1007/978-1-62703-646-7_8.

64. Price, M.N., Dehal, P.S., and Arkin, A.P. (2009). FastTree: computing large minimum evolution trees with profiles instead of a distance matrix. Mol Biol Evol 26, 1641–1650. 10.1093/molbev/msp077.

65. Yu, G. (2020). Using ggtree to Visualize Data on Tree-Like Structures. Curr Protoc Bioinformatics 69, e96. 10.1002/cpbi.96.

66. Sherrill-Mix, S. (2025). taxonomizr: Functions to Work with NCBI Accessions and Taxonomy.

67. Fu, L., Niu, B., Zhu, Z., Wu, S., and Li, W. (2012). CD-HIT: accelerated for clustering the next-generation sequencing data. Bioinformatics 28, 3150–3152. 10.1093/bioinformatics/bts565.

68. Bailey, T.L., Boden, M., Buske, F.A., Frith, M., Grant, C.E., Clementi, L., Ren, J., Li, W.W., and Noble, W.S. (2009). MEME SUITE: tools for motif discovery and searching. Nucleic Acids Res 37, W202–208. 10.1093/nar/gkp335.

69. Reis, A.C., and Salis, H.M. (2020). An Automated Model Test System for Systematic Development and Improvement of Gene Expression Models. ACS Synth Biol 9, 3145–3156. 10.1021/acssynbio.0c00394.

70. Grant, C.E., Bailey, T.L., and Noble, W.S. (2011). FIMO: scanning for occurrences of a given motif. Bioinformatics 27, 1017–1018. 10.1093/bioinformatics/btr064.

71. Rombel, I.T., Sykes, K.F., Rayner, S., and Johnston, S.A. (2002). ORF-FINDER: a vector for high-throughput gene identification. Gene 282, 33–41. 10.1016/s0378-1119(01)00819-8.

72. Liao, Y., Smyth, G.K., and Shi, W. (2019). The R package Rsubread is easier, faster, cheaper and better for alignment and quantification of RNA sequencing reads. Nucleic Acids Res 47, e47. 10.1093/nar/gkz114.

73. Chen, Y., Chen, L., Lun, A.T.L., Baldoni, P.L., and Smyth, G.K. (2025). edgeR v4: powerful differential analysis of sequencing data with expanded functionality and improved support for small counts and larger datasets. Nucleic Acids Res 53. 10.1093/nar/gkaf018.

74. Rabinowitz, J.D., and Kimball, E. (2007). Acidic acetonitrile for cellular metabolome extraction from Escherichia coli. Anal Chem 79, 6167–6173. 10.1021/ac070470c.

