## Supplemental Figures for "RNA-templated gene synthesis converges on membrane depolarization for antiviral defense"

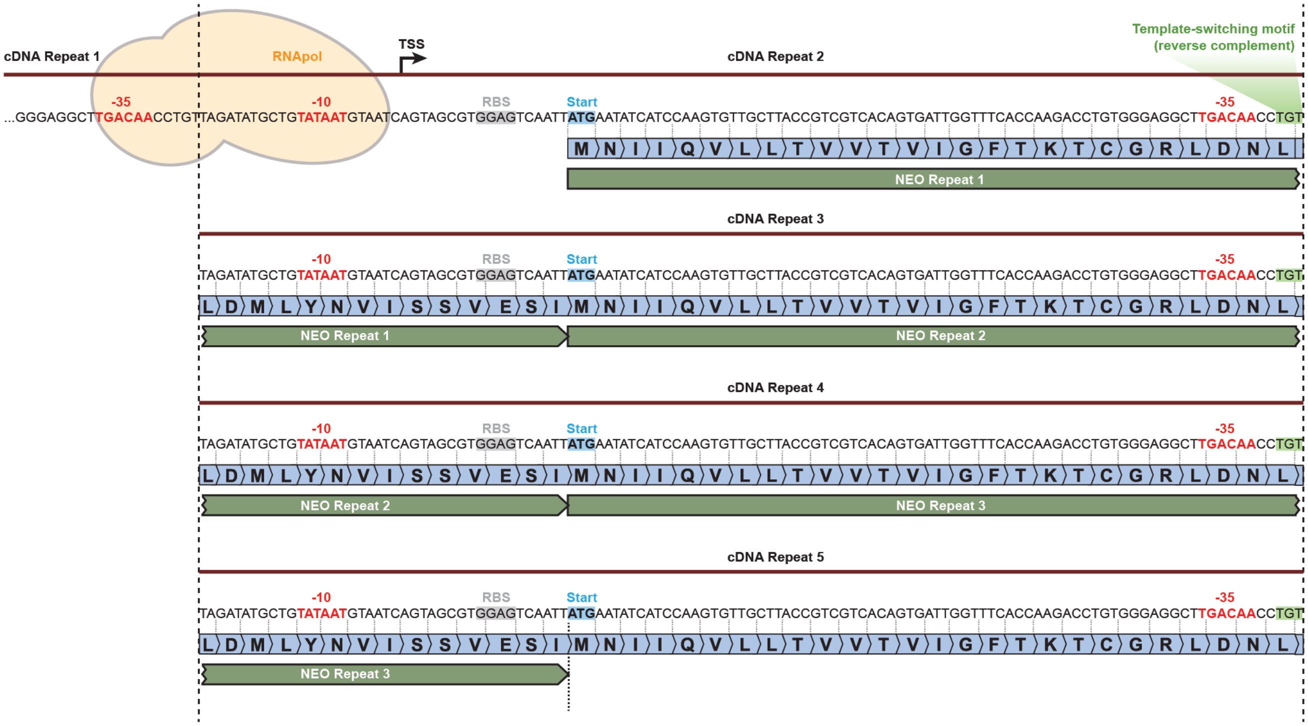


**Supplemental Figure S1. Transcription and translation of ccDNA repeats in the DRT2 system**. Schematic representation of the ccDNA and *neo* mRNA transcription and translation processes in the *Kpn*DRT2 system (*NC_012731.1*) showing cDNA repeats and the associated promoter elements. Each cDNA repeat is indicated with its corresponding -35 and -10 promoter elements (red). The first and second cDNA repeats bring together two promoter elements together to reveal a complete transcription start site (TSS) (black arrow). The second cDNA repeat is used as a template for transcription by RNA polymerase (RNApol), initiating at the TSS, producing a *neo* mRNA. Subsequent cDNA repeats (cDNA Repeats 2 through 5) show the sequential arrangement of promoter elements and start codons (blue).

**A**

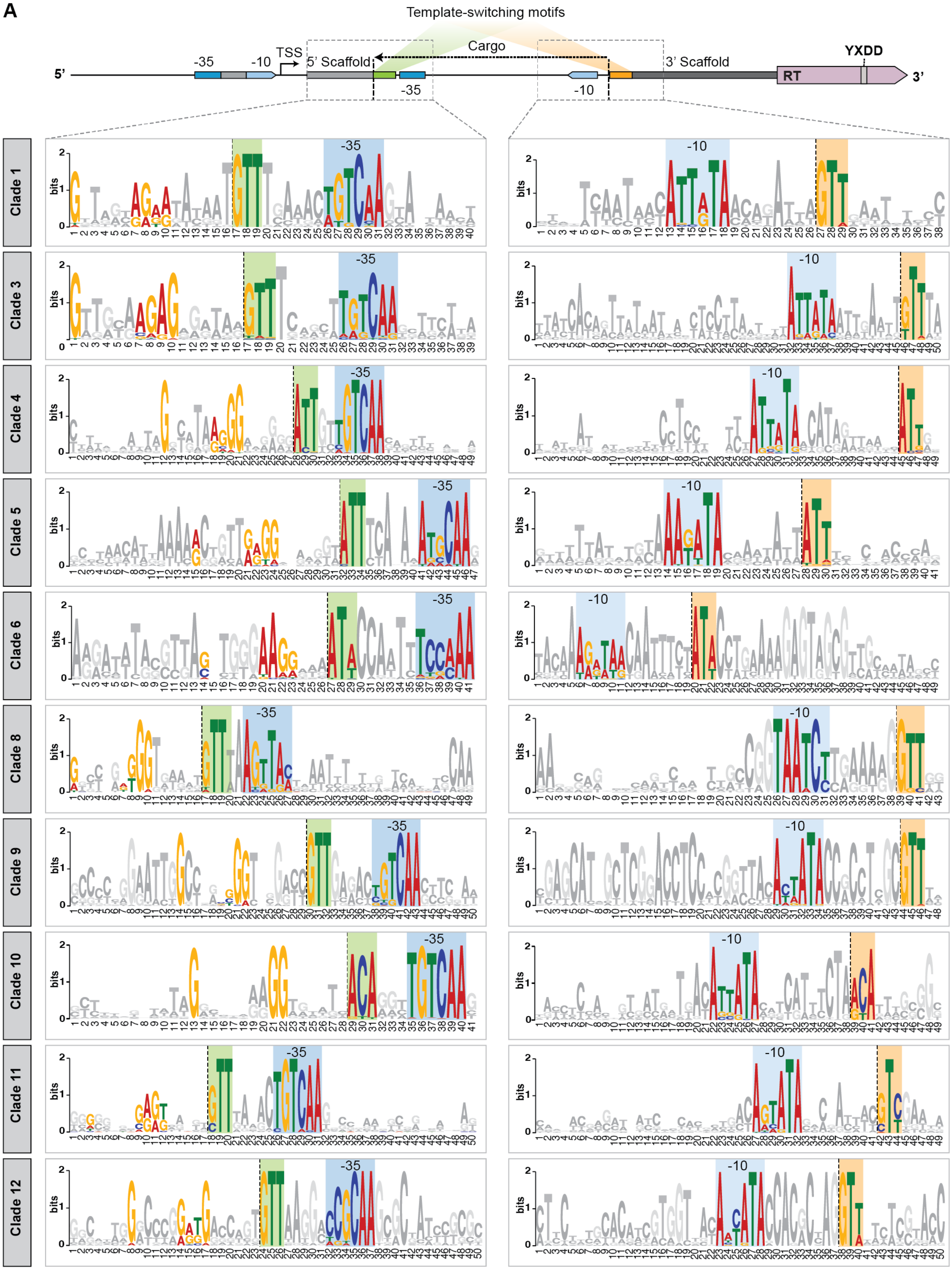

Template-switching motifs
5’
-35
-10
TSS
5’ Scaffold
-35
Cargo
-10
3’ Scaffold
RT
YXDD
3’
bits
2
1
0
Clade 1
-35
-10
Clade 3
-35
-10
Clade 4
-35
-10
Clade 5
-35
-10
Clade 6
-35
-10
Clade 8
-35
-10
Clade 9
-35
-10
Clade 10
-35
-10
Clade 11
-35
-10
Clade 12
-35
-10

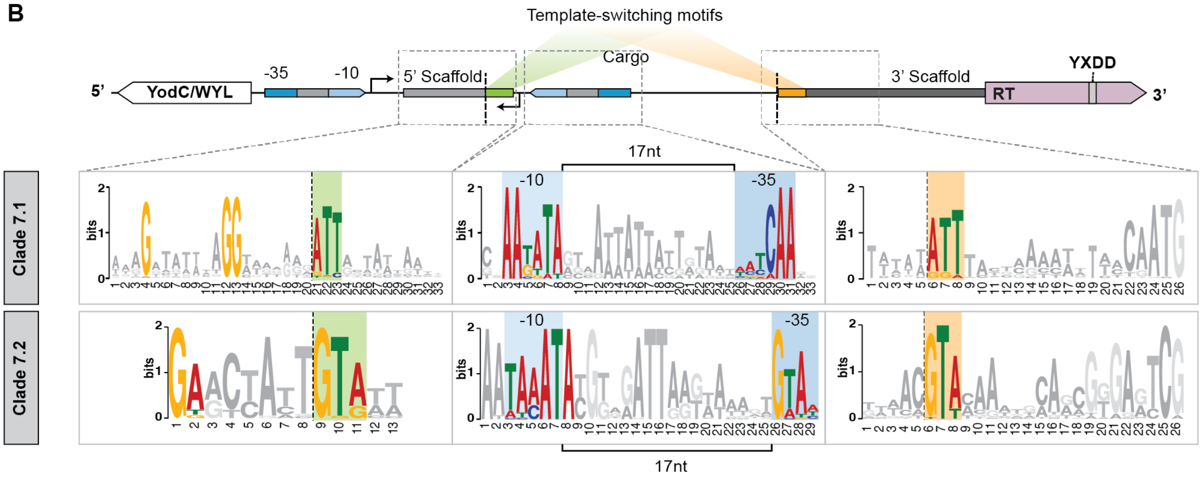


**Supplemental Figure S2. Clade-aware motif identification defines *neo*RNA architecture.** **(A-B)** Predicted *neo*RNA motifs identified from each DRT2 clade are depicted with their position weight matrices (PWMs) and representative neoRNA schematics. The PWMs show the nucleotide frequency at each position within the motifs, highlighting conserved sequence features. **(A)** Representative neoRNA schematics illustrate the structural features and locations of the predicted motifs within the neoRNA sequences. **(B)** DNA signatures of clade 7 neoRNAs differ from those of other DRT2 clades. Unlike neoRNA signatures from other clades (top), clade 7 neoRNA motifs contain an intact transcription start site (TSS) oriented in the reverse direction within the cargo sequence of a single-repeat cDNA. This configuration distinguishes clade 7 from other analyzed DRT2 clades. Although conserved DNA signatures are observed in the 5’ and 3’ scaffold regions, the only -10 and -35 elements are arranged in a transcriptionally competent orientation on the chromosome and preserved after RCRT.

**A**

**B**

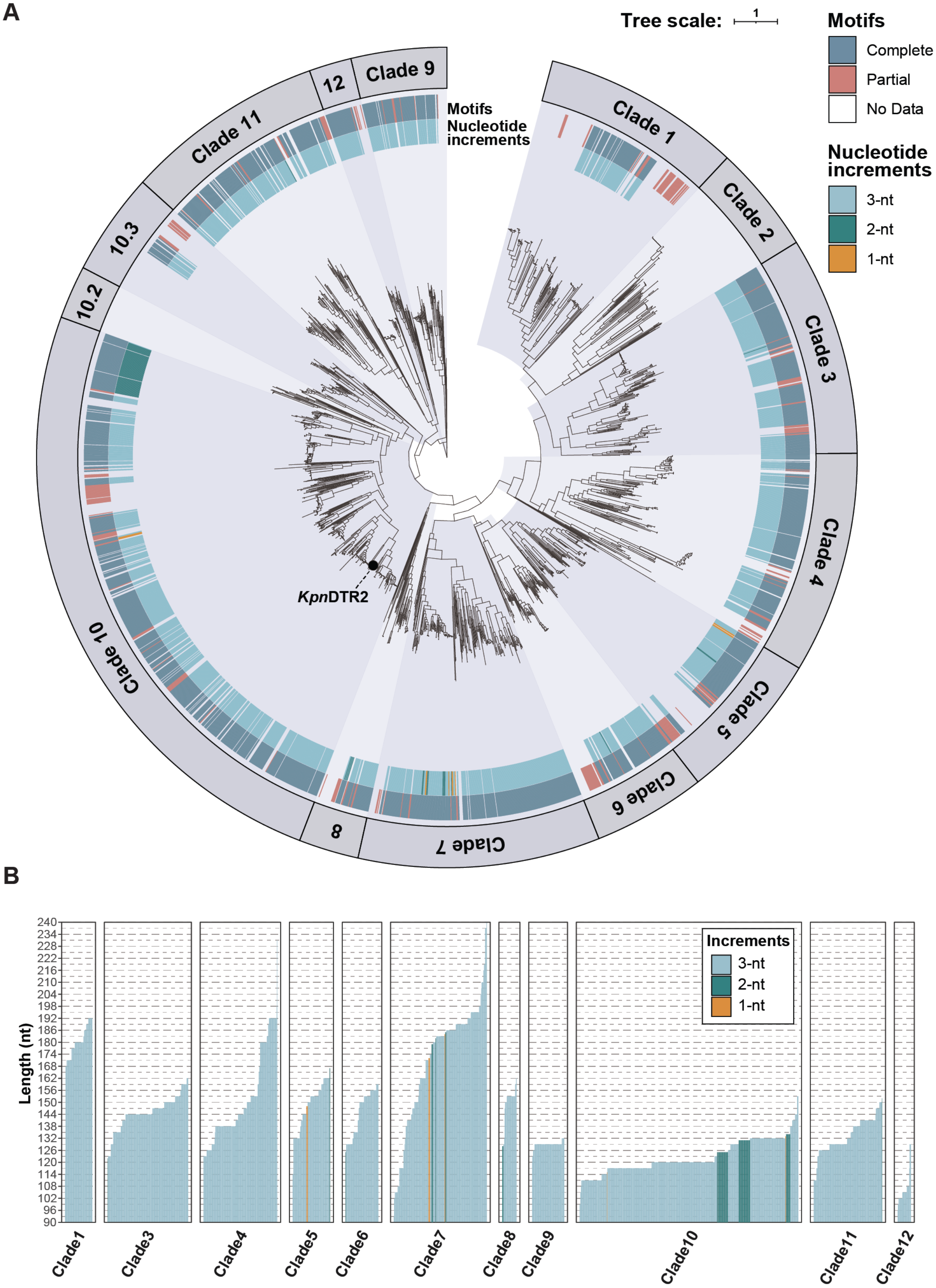

Tree scale: 1
Motifs
Complete
Partial
No Data
Nucleotide increments
3-nt
2-nt
1-nt
Motifs
Nucleotide increments
Clade 1
Clade 2
Clade 3
Clade 4
Clade 5
Clade 6
Clade 7
8
Clade 10
10.2
10.3
Clade 11
12
Clade 9
KpnDTR2
Length (nt)
240
234
228
222
216
210
204
198
192
186
180
174
168
162
156
150
144
138
132
126
120
114
108
102
96
90
Increments
3-nt
2-nt
1-nt
Clade1
Clade3
Clade4
Clade5
Clade6
Clade7
Clade8
Clade9
Clade10
Clade11
Clade12

**Supplemental Figure S3. Predicted neoRNA templates vary in length but predominantly occur in three nucleotide increments.** **(A)** Mapping predicted neoRNAs onto DRT2 phylogeny. The inner ring indicates the completeness of DNA motif predictions: complete motifs (dark blue), partial motifs either missing 3’ or 5’ template-switching motifs (pink), and no detectable motif (white). The outer ring illustrates nucleotide increment lengths within predicted cargo sequences, 3nt increments (light blue), 2nt increments (dark green), and 1nt increments (orange). The position of the *Kpn*DRT2 sequence within clade 10 is highlighted for reference. **(B)** Predicted template sequences in DRT2 systems exhibit variability in length, ranging from approximately 90nt to 240nt. Each bar represents an individual DRT2 cargo sequence, color-coded based on nucleotide increment length: sequences colored using the same color-coding as panel A. A majority (94.69%, n=1,873) of the cargo sequences maintain precise 3nt increments, except a small subclade of clade 10 that maintains cargo sequences in 2nt increments (teal). Under sampling in clades 2 and 10.2 limit reliable neoRNA predictions.

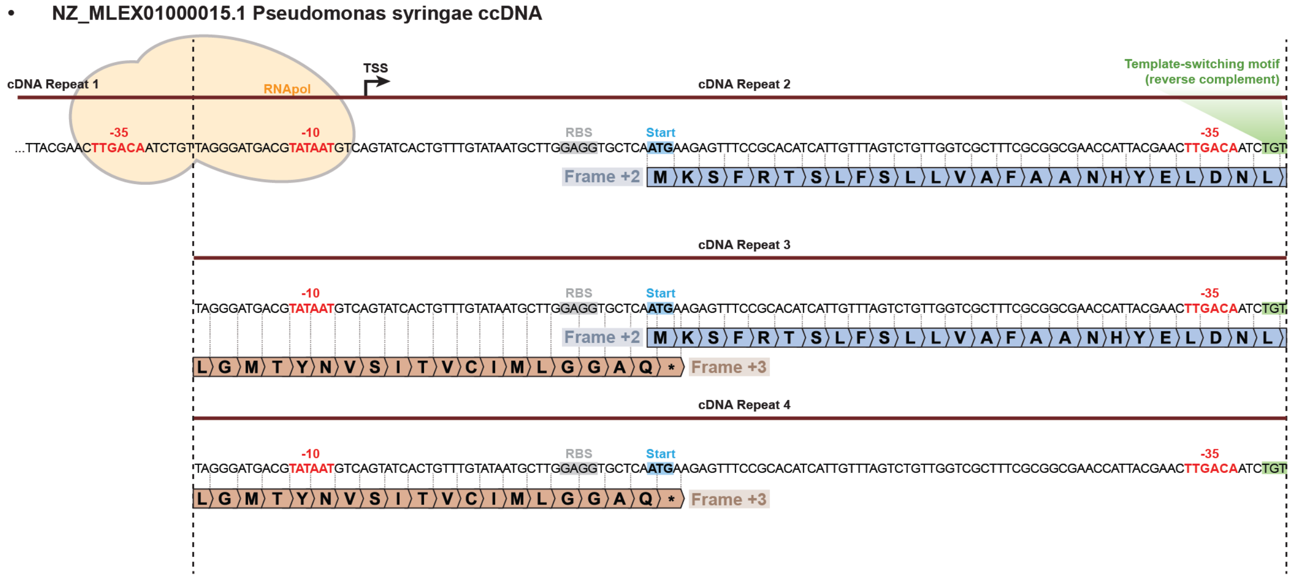


**Supplemental Figure S4. Subset of predicted NEOs in clade 10 end with a stop codon.** Example of a predicted frameshift and stop codon in a clade 10 DRT2 system (NZ_MLEX01000015.1, *Pseudomonas syringae*). Shown are three tandem cDNA repeats with the -10 (TATAAT) and -35 (TGACAA) promoter elements annotated in red, the ribosome-binding site (RBS) and start codon (ATG) indicated above the sequence, and the repeat boundary marked by the template-switching motif (green, reverse complement). In repeat 1 the coding sequence translates in frame +2 (blue). At the junction between repeats, the 2nt offset forces a +1 frameshift so that translation of repeat 2 proceeds in frame +3 (brown), introducing an in-frame stop codon before the next start codon.

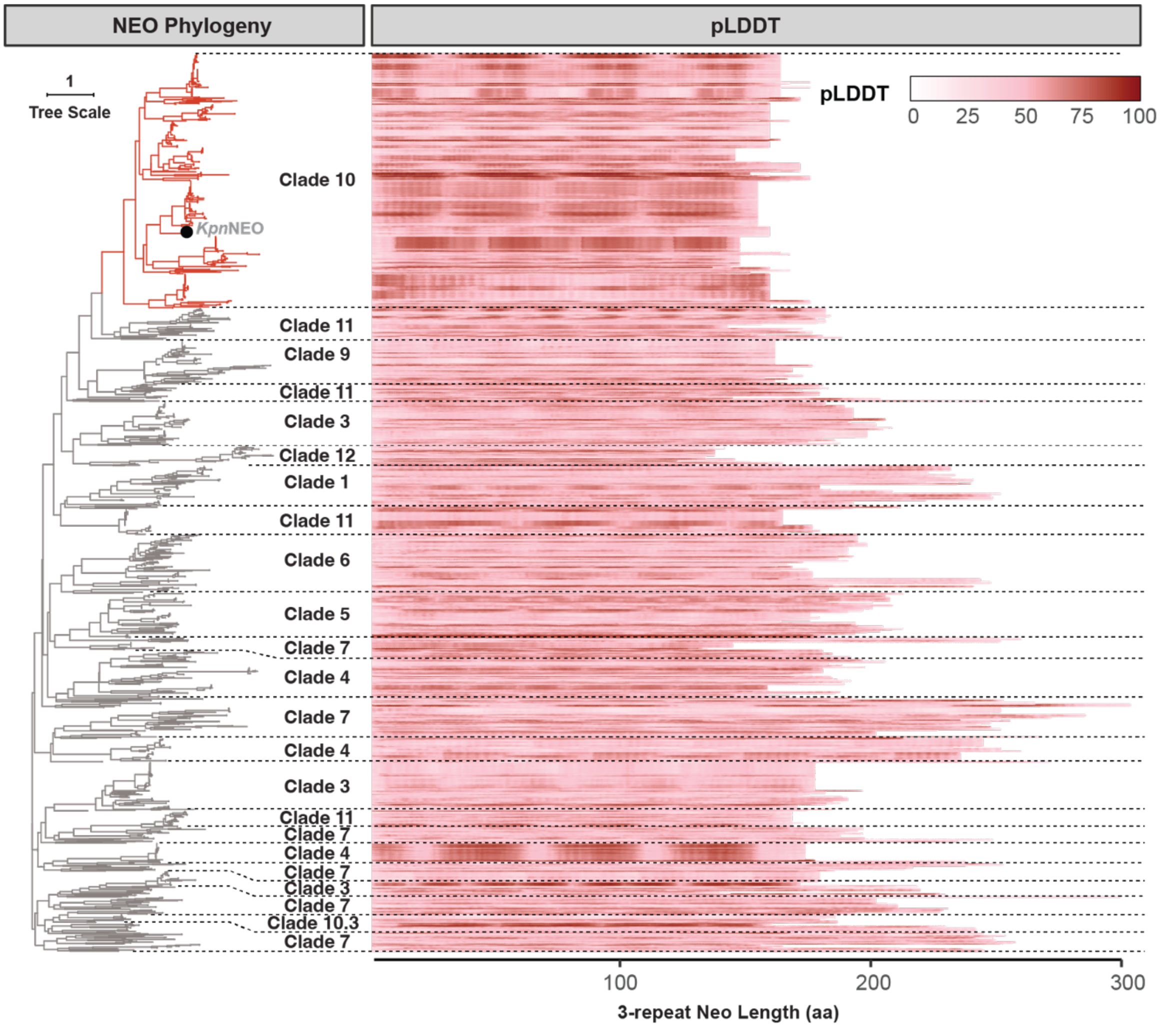


**Supplemental Figure S5. Predicted NEO proteins are diverse.** (**Left**) A maximum-likelihood phylogeny of predicted NEO proteins (n=1,856) from each of the different DRT2 clades. NEO proteins are predicted from three-repeat concatenated neoRNA templates. NEO homologs are labled according to the DRT2 clade that they are associated with in **Figure 1B.** (**Right**) pLDDT scores of each residues from AlphaFold2 predicted NEO structures. Higher pLDDT scores colored in red while lower scores assigned to its lighter shades.

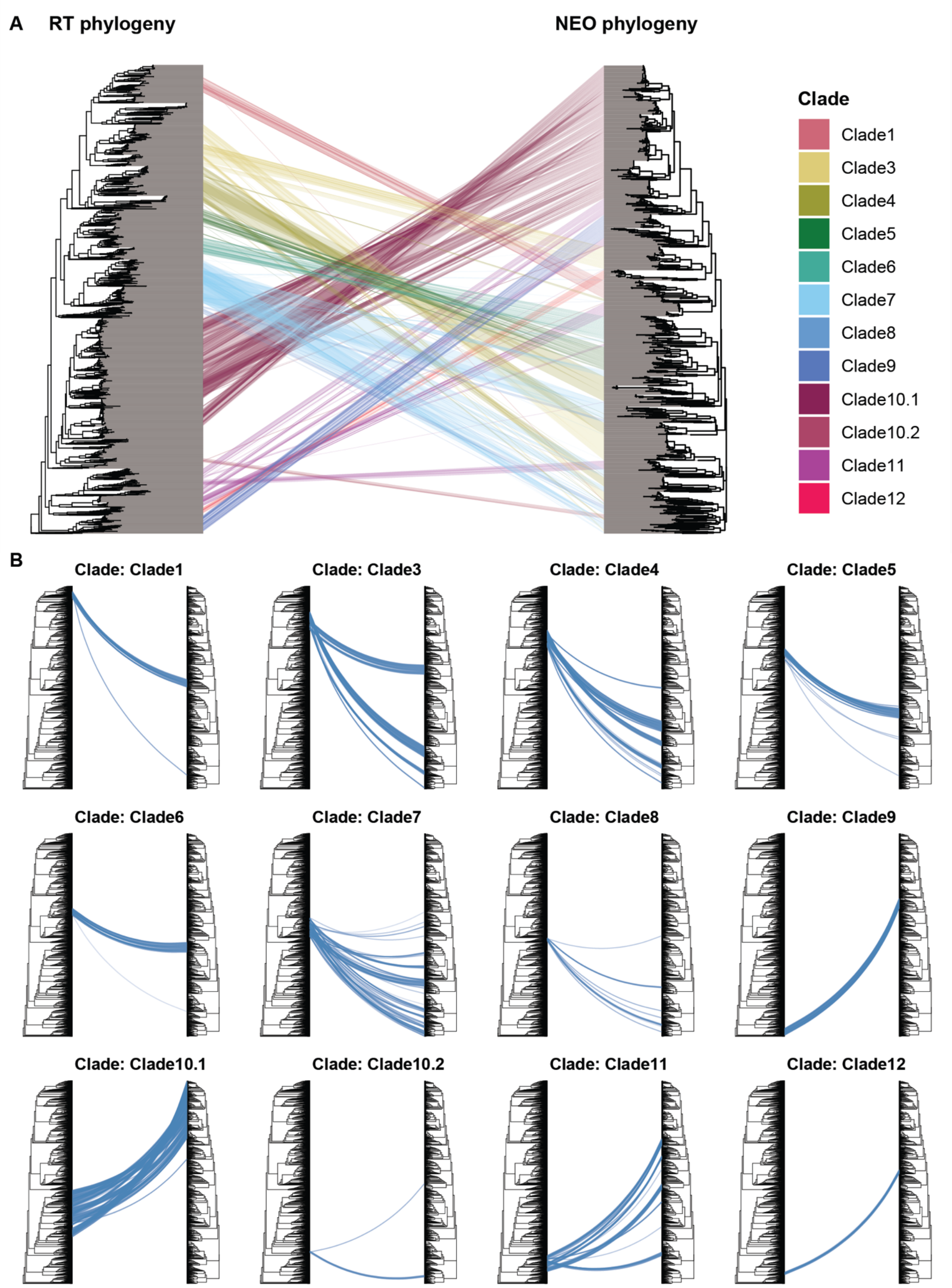

A
RT phylogeny
NEO phylogeny
Clade
Clade1
Clade3
Clade4
Clade5
Clade6
Clade7
Clade8
Clade9
Clade10.1
Clade10.2
Clade11
Clade12
B
Clade: Clade1
Clade: Clade3
Clade: Clade4
Clade: Clade5
Clade: Clade6
Clade: Clade7
Clade: Clade8
Clade: Clade9
Clade: Clade10.1
Clade: Clade10.2
Clade: Clade11
Clade: Clade12


57

**Supplemental Figure S6. Comparison of DRT2 RT and NEO phylogenies shows variable correspondence across clades.** **(A)** Side-by-side trees for RTs (**left**) and their cognate predicted NEO proteins (**right**) from DRT2 systems. Each line connects an RT to the NEO encoded at the same locus, with line colors indicating the RT-defined clade. **(B)** RTs from each clade (1-12) are connected to their associated NEOs by blue lines. In several clades (1, 5, 6, 9, 10, and 12), NEOs linked to a given RT cluster together on the NEO tree, suggesting that members of each RT clade share similar cargos. In contrast, other clades (3, 4, 7, 8, and 11) are associated with a more diverse set of NEO sequences. Notably, despite the amino acid sequence diversity among these NEOs, the nucleic acid motifs recognized by their RTs (e.g., 5′ and 3′ scaffolds, template-switching motifs) are conserved—supporting the idea that RTs and NEOs have co-evolved.

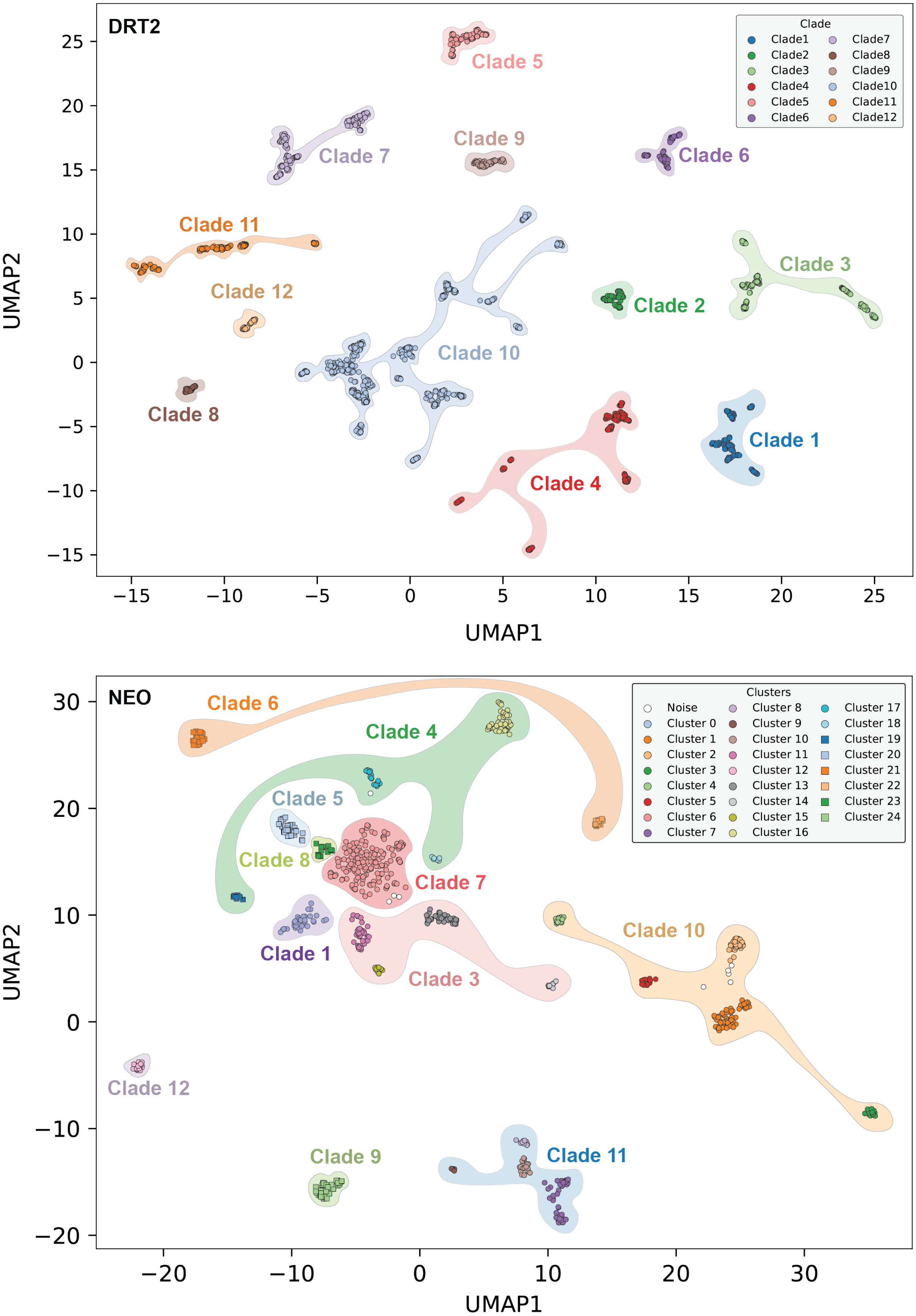

DRT2
Clade 5
Clade 7
Clade 9
Clade 6
Clade 11
Clade 12
Clade 3
Clade 2
Clade 10
Clade 8
Clade 4
Clade 1
Clade
Clade1
Clade2
Clade3
Clade4
Clade5
Clade6
Clade7
Clade8
Clade9
Clade10
Clade11
Clade12
UMAP2
25
20
15
10
5
0
−5
−10
−15
−15
−10
−5
0
5
10
15
20
25
UMAP1
NEO
Clade 6
Clade 4
Clade 5
Clade 8
Clade 7
Clade 1
Clade 3
Clade 10
Clade 12
Clade 9
Clade 11
Clusters
Noise
Cluster 0
Cluster 1
Cluster 2
Cluster 3
Cluster 4
Cluster 5
Cluster 6
Cluster 7
Cluster 8
Cluster 9
Cluster 10
Cluster 11
Cluster 12
Cluster 13
Cluster 14
Cluster 15
Cluster 16
Cluster 17
Cluster 18
Cluster 19
Cluster 20
Cluster 21
Cluster 22
Cluster 23
Cluster 24
UMAP2
30
20
10
0
−10
−20
−20
−10
0
10
20
30
UMAP1


69

**Supplemental Figure S7. Comparison of DRT2 and NEOs shows clade separation for RTs but extensive inter-clade mixing for NEOs.** **(Top)** Uniform Manifold Approximation and Projection (UMAP) of 3,012 RT protein sequences colored by clade. RTs form well-separated islands, consistent with strong clade structure. Background shadings and point colors indicate the RT clade of origin. **(Bottom)** UMAP of 1,856 predicted NEO proteins. Background shadings indicate the RT clade of origin, whereas point colors denote unsupervised sequence clusters. Many NEO clusters contain members from multiple RT clades and overlap in the embedding, while a few clades remain more isolated. The pattern indicates that NEO sequences are frequently shared across RT lineages and supports modular pairing or diversification independent of RT evolution.

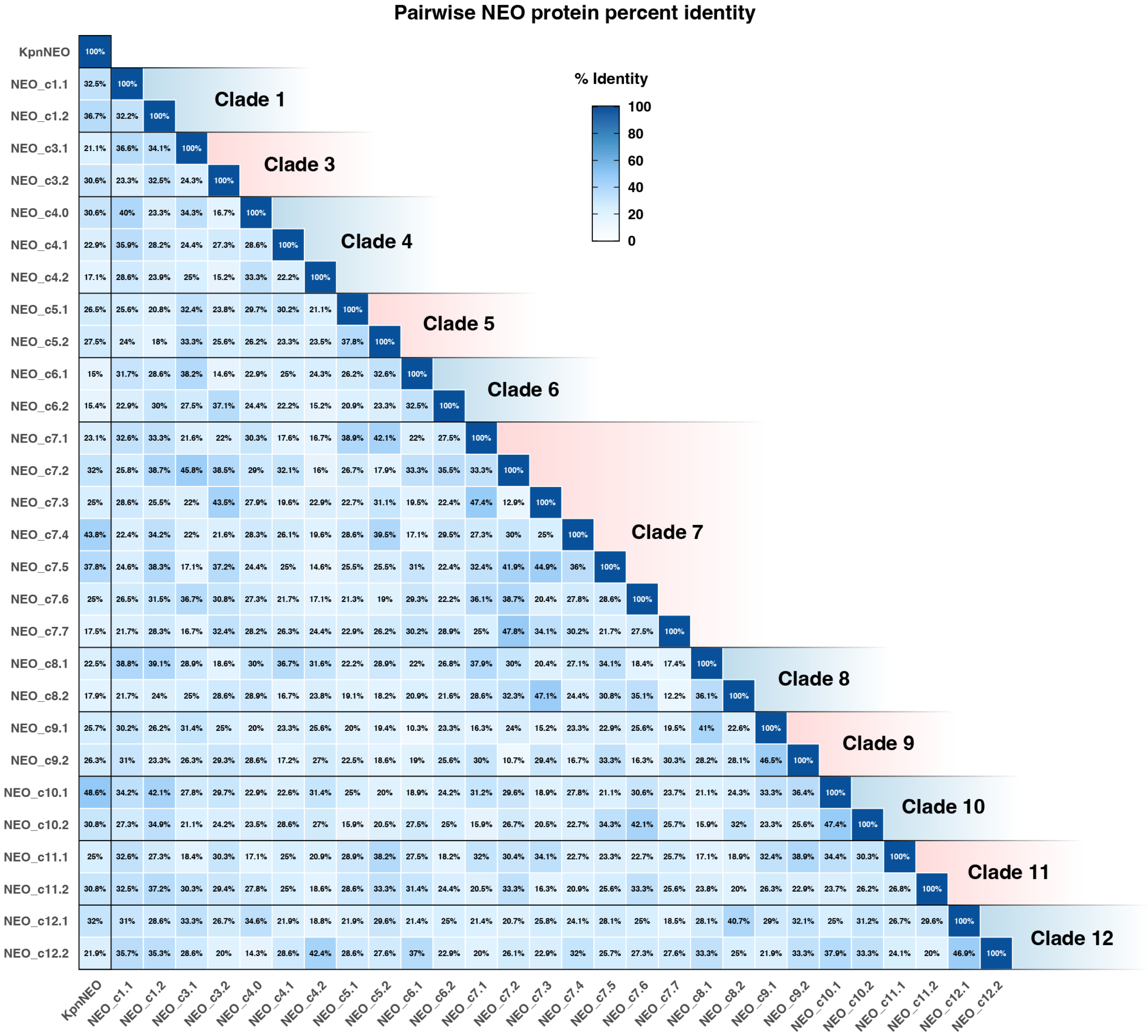


**Supplemental Figure S8. Candidate NEO peptide sequences share low identity.** Pair-wise comparison of NEO peptides reveals low percentage identity between candidate NEOs ranging from 10.3% to 48.6%.

### Supplemental Figure S9

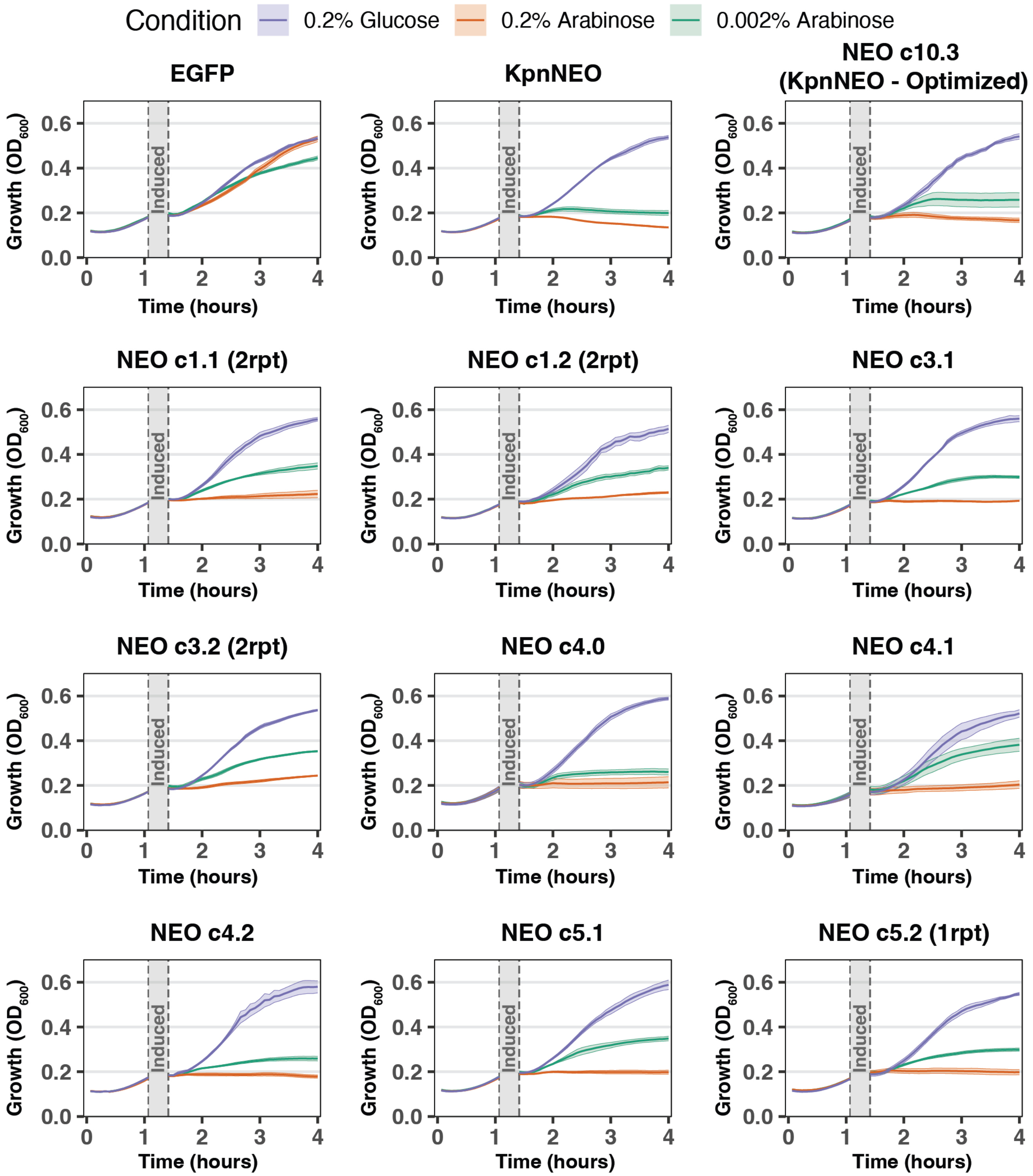

### Supplemental Figure S9 cont’d

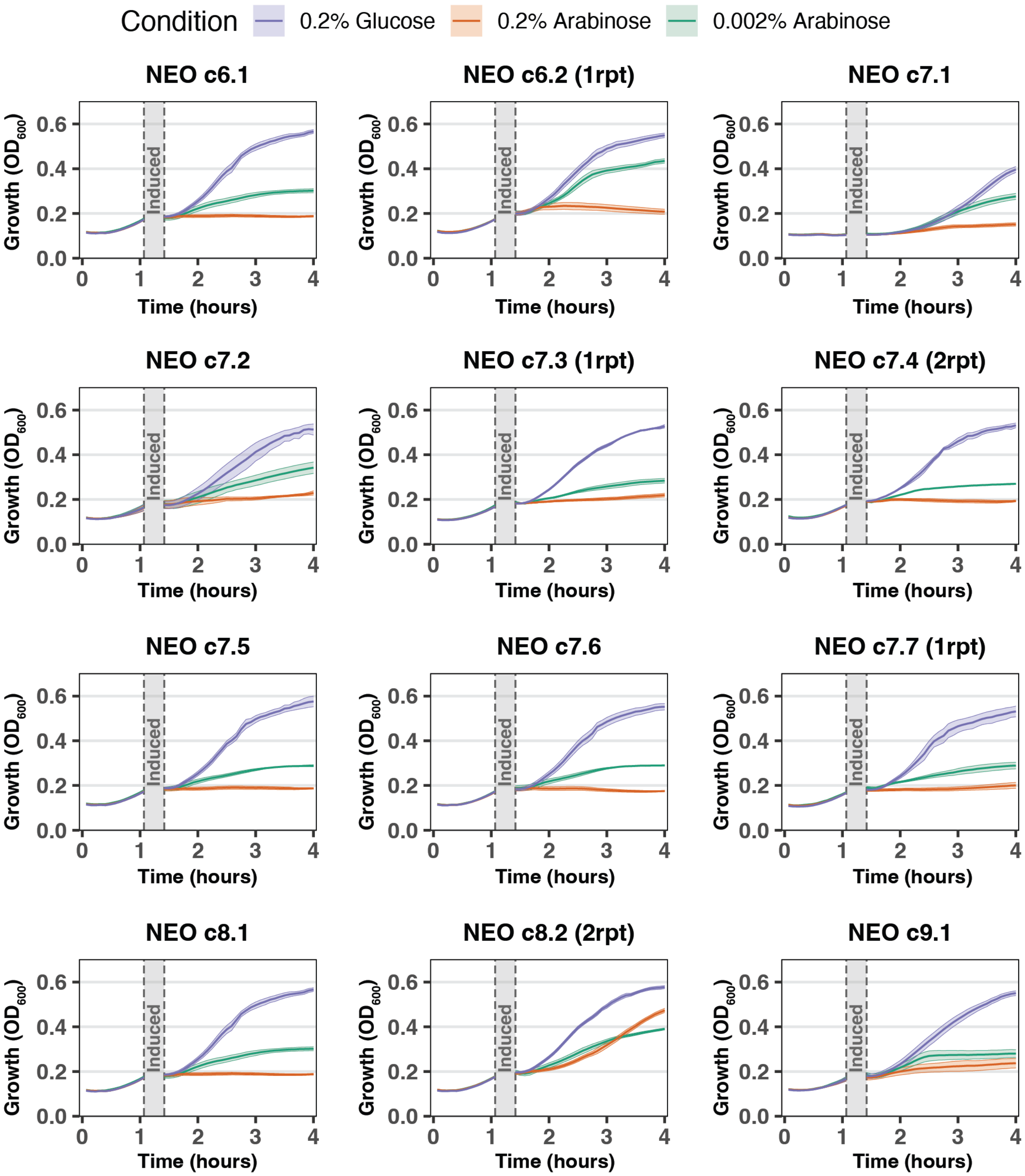

#### Supplemental Figure S9 cont’d

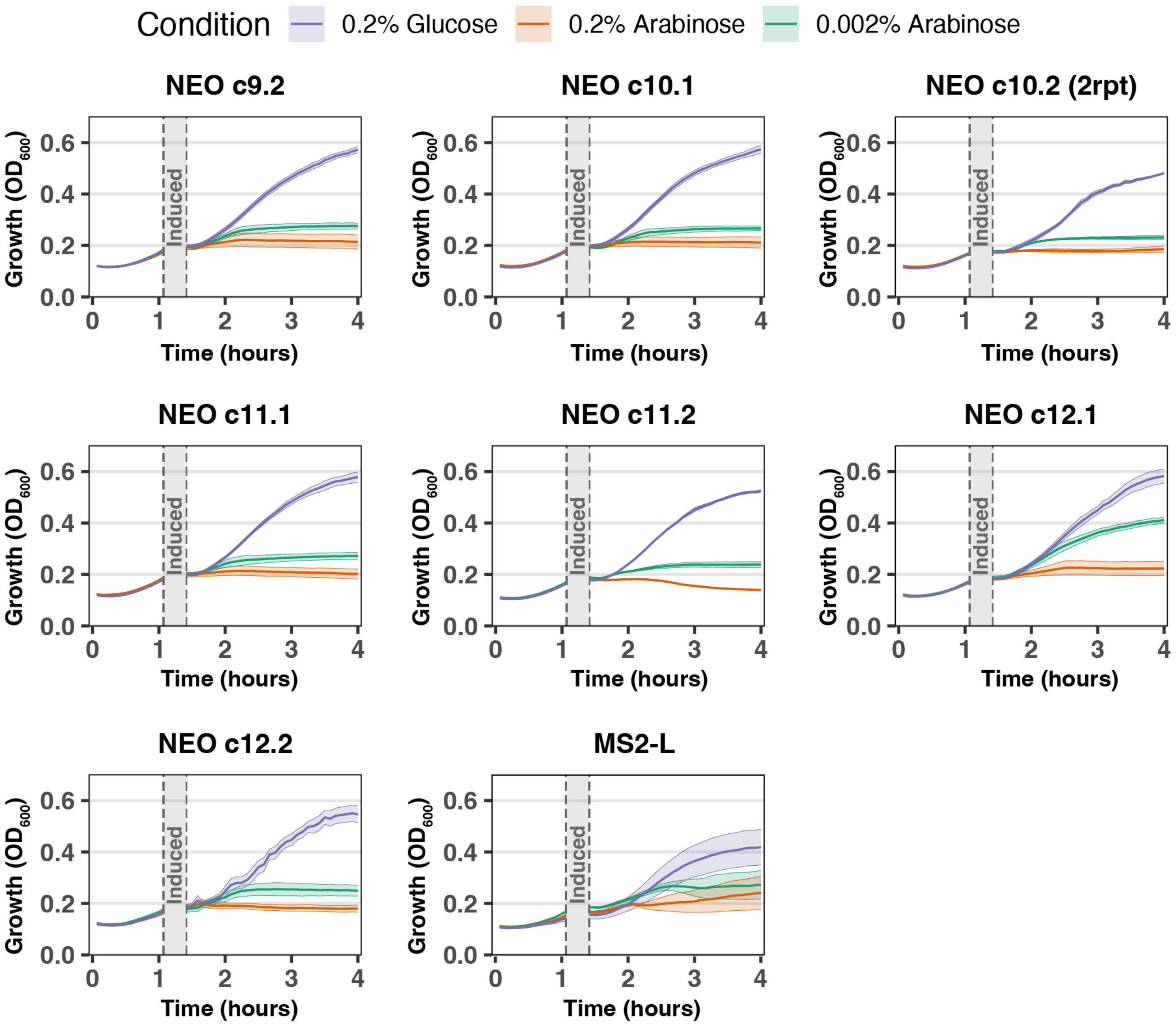


**Supplemental Figure S9 Growth curves demonstrate that expression of predicted NEO sequences trigger growth arrest in *E. coli*.** *E. coli* MG1655 cells containing NEOs, EGFP or MS2-L were grown in LB medium supplemented with 0.2% glucose for repression of gene expression (blue), or supplemented with 0.2% arabinose (orange) or 0.02% arabinose (green) for the induction of an arabinose inducible promoter. Growth ($OD_{600}$) was measured every 5 minutes for 4 hours using 96-well plate reader. Solid lines show the mean $OD_{600}$ at each time point; shaded bands indicate ± SEM (standard error of the mean) ($n = 6$, biological triplicates of technical duplicates). The vertical dashed lines and gray shading denote the induction window, during which corresponding inducers were added.

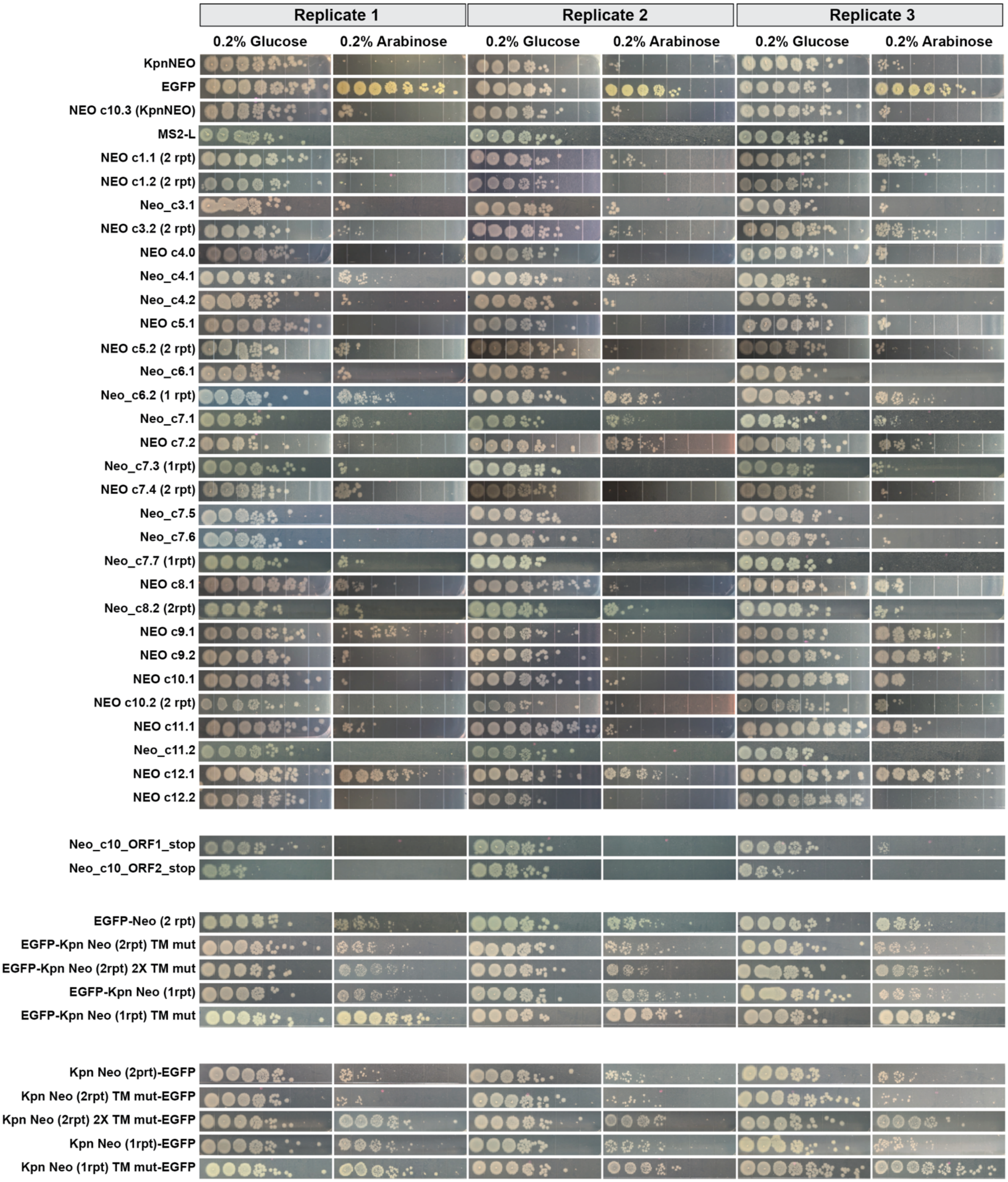


**Supplemental Figure S10. Solid agar growth assays for NEO and TM-mutants.** *E. coli* MG1655 carrying arabinose-inducible constructs were tested on LB agar containing either 0.2% glucose or 0.2% arabinose. For each construct, eight 10-fold serial dilutions were spotted left to right from highest to lowest cell density and plates were imaged after overnight incubation 37°C.

Tested constructs include native NEOs from multiple DRT2 clades, one-, two-, or three-repeat variants, EGFP-tagged NEOs, TM-mutants of *Kpn*NEO, the MS2 lysis protein (positive control for membrane-acting toxicity), and EGFP alone (negative control). Under glucose repression all strains grow across dilutions. Under arabinose induction most NEO constructs show reduced plating efficiency compared to EGFP or significantly reduced colony sizes, with toxicity varying by clade and repeat number. TM-mutants restore growth relative to their wild-type counterparts. Multiple plates represent independent sets of constructs; lane labels identify the specific NEO tested in each panel.

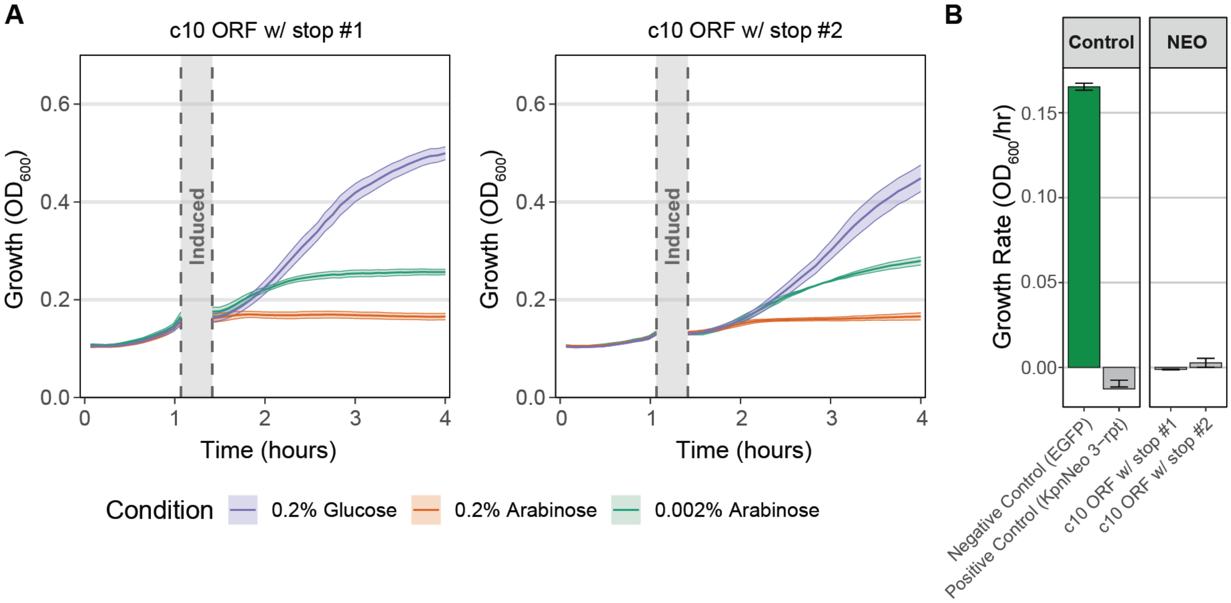



**Supplemental Figure S11. Stop codon containing clade 10 cargos inhibit cell growth.** **(A)** Growth curves for two clade 10 ORFs that harbor an in-frame stop codon due to the 2nt increment frameshift at ccDNA junctions (**see Supplemental Fig. S4**). Cultures carrying arabinose-inducible constructs were grown with 0.2% glucose (repressed), or induced with 0.2% or 0.02% arabinose. The shaded interval marks induction. Both stop-containing ORFs arrest growth upon induction, while growth under glucose repression proceeds. Curves show mean ± SEM (n = 6, biological triplicates of technical duplicates). **(B)** Post-induction growth rates for controls and the two stop-containing ORFs. EGFP is the negative control, *Kpn*NEO (3-repeat) is the positive toxicity control. The stop-containing ORFs reduce growth rates to levels comparable to the positive control.

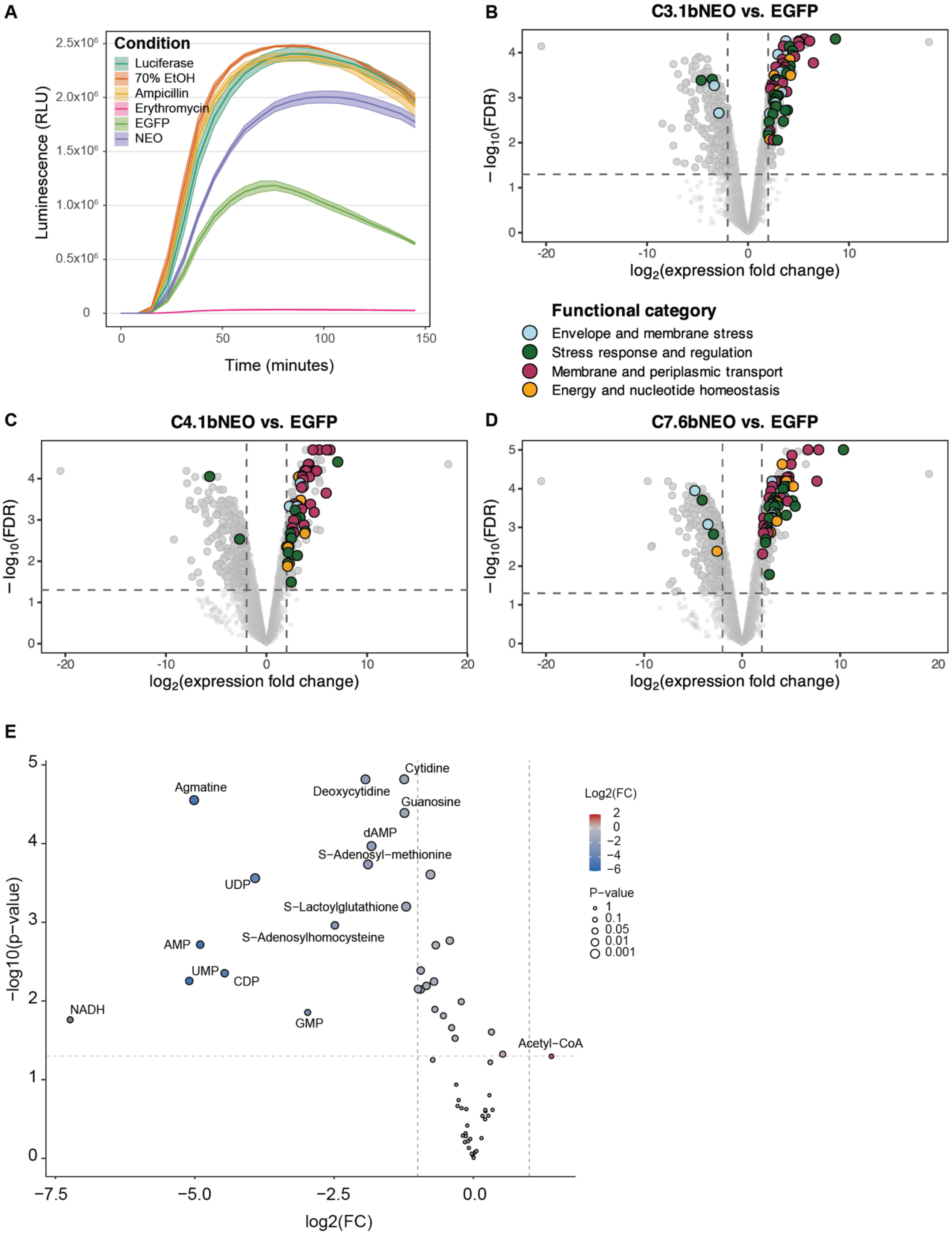

A
Luminescence (RLU)
$2.5 \times 10^6$
$2.0 \times 10^6$
$1.5 \times 10^6$
$1.0 \times 10^6$
$0.5 \times 10^6$
0
Condition
Luciferase
70% EtOH
Ampicillin
Erythromycin
EGFP
NEO
0 50 100 150
Time (minutes)
B
C3.1bNEO vs. EGFP
$-\log_{10}$(FDR)
4
3
2
1
0
-20 -10 0 10
$\log_2$(expression fold change)
Functional category
Envelope and membrane stress
Stress response and regulation
Membrane and periplasmic transport
Energy and nucleotide homeostasis
C
C4.1bNEO vs. EGFP
$-\log_{10}$(FDR)
4
3
2
1
0
-20 -10 0 10 20
$\log_2$(expression fold change)
D
C7.6bNEO vs. EGFP
$-\log_{10}$(FDR)
5
4
3
2
1
0
-20 -10 0 10 20
$\log_2$(expression fold change)
E
−log10(p−value)
5
4
3
2
1
0
Agmatine
Cytidine
Deoxycytidine
Guanosine
dAMP
S−Adenosyl−methionine
UDP
S−Lactoylglutathione
S−Adenosylhomocysteine
AMP
UMP
CDP
NADH
GMP
Acetyl−CoA
−7.5 −5.0 −2.5 0.0
log2(FC)
Log2(FC)
2
0
−2
−4
−6
P−value
1
0.1
0.05
0.01
0.001

**Supplemental Figure S12. NEO does not impact *in vitro* transcription or translation.** **(A)** *In vitro* transcription-translation (TXTL) assay coupled to a luciferase reporter. DNA templates encoding luciferase alone or with EGFP or a 3-repeat NEO were added to TXTL reactions and luminescence was monitored over time. Additives (70% ethanol, ampicillin, or erythromycin (positive control)) were included in luciferase only reactions as controls. Shaded bands indicate standard error of the mean (SEM) ($n = 3$ biological replicates). Erythromycin collapsed the luciferase signal, confirming assay sensitivity, whereas reactions programmed with NEO produced signal similar to non-inhibitory controls, indicating that NEO does not directly block transcription/translation. EGFP shows the expected intermediate curve due to increased expression burden. **(B-D)** RNA-seq of *E. coli* MG1655 cells expressing representative NEOs from distinct clades (clade 3.1b , clade 4.1b, clade 7.6b) compared with EGFP controls ($n = 2$ biological replicates). Volcano plots show $\log_2$ fold-change and $-\log_{10}(\text{FDR})$, respectively, whereas vertical dashed lines denote $|\log_2 \text{FC}| = 2$ cut-off and the horizontal dashed line marks FDR = 0.05. Maroon points are differentially expressed genes passing both thresholds. Each NEO elicits a transcriptional program enriched for membrane-associated transporters and envelope-stress genes, mirroring the signature observed with *Kpn*NEO and consistent with a membrane-associated mode of action. **(E)** Metabolomic changes in cells expressing NEO. Volcano plot showing differential abundance of 80 intracellular metabolites between NEO-expressing cells and the EGFP control ($n = 6$ biological replicates). The x-axis represents $\log_2$ fold-change ($\log_2 \text{FC}$), and the y-axis represents $-\log_{10}(\text{p-value})$. Points are colored according to $\log_2 \text{FC}$ (blue = decreased, red = increased) and scaled by p-value (larger circles = greater significance). Vertical dashed lines indicate a $\pm 1.0 \log_2(\text{FC})$ threshold, and the horizontal dashed line marks $p = 0.05$. In NEO expression cells, Agmatine is significantly ($p < 10^{-10}$) upregulated. Agmatine is a decarboxylated polyamine precursor, and its accumulation is consistent with membrane stress, perturbed polyamine homeostasis, or activation of stress-responsive metabolic pathways. Several nucleotides and redox-active metabolites (e.g., NADH, AMP, UMP, CDP) show marked depletion in NEO-expressing cells, reflecting broad energetic and redox disruption, whereas elevated acetyl-CoA levels on the right might reflect stress-associated metabolic shifts.

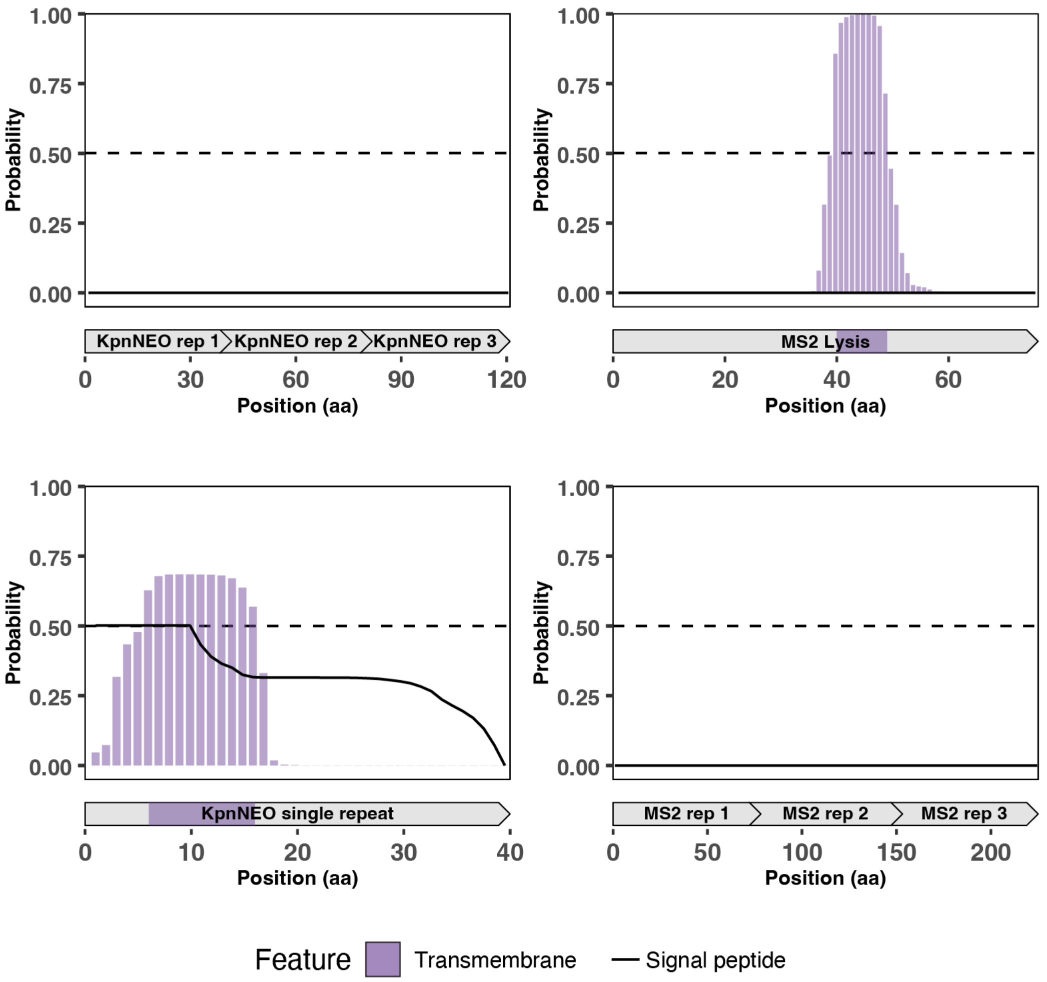


**Supplemental Figure S13. DeepTMHMM fails to predict transmembrane domains from repetitive peptide sequences including *in silico* generated three copies of MS2 Lysis protein.** DeepTMHMM was first used to predict potential TM domains in *Kpn*NEO encoded as a three-repeat peptide. No TM segment was predicted. As a positive control, single-copy MS2 lysis protein returned a TM prediction at residues 38-48. To test whether repeat architecture confounds the predictor, we then queried a single *Kpn*NEO repeat and an in-silico MS2-L trimer, which yielded a TM call in the single-repeat *Kpn*NEO but not in the MS2-L trimer, indicating that the algorithm fails to detect TM domains in tandem-repeat peptides. The figure shows DeepTMHMM transmembrane probability profiles plotted along residue position for four queries, with predicted TM probability displayed as vertical purple bars and the horizontal dashed line indicating the 0.5 call threshold; beneath each plot, linear cartoons with horizontal arrows depict the peptide length used for the query.

### Supplemental Figure S14

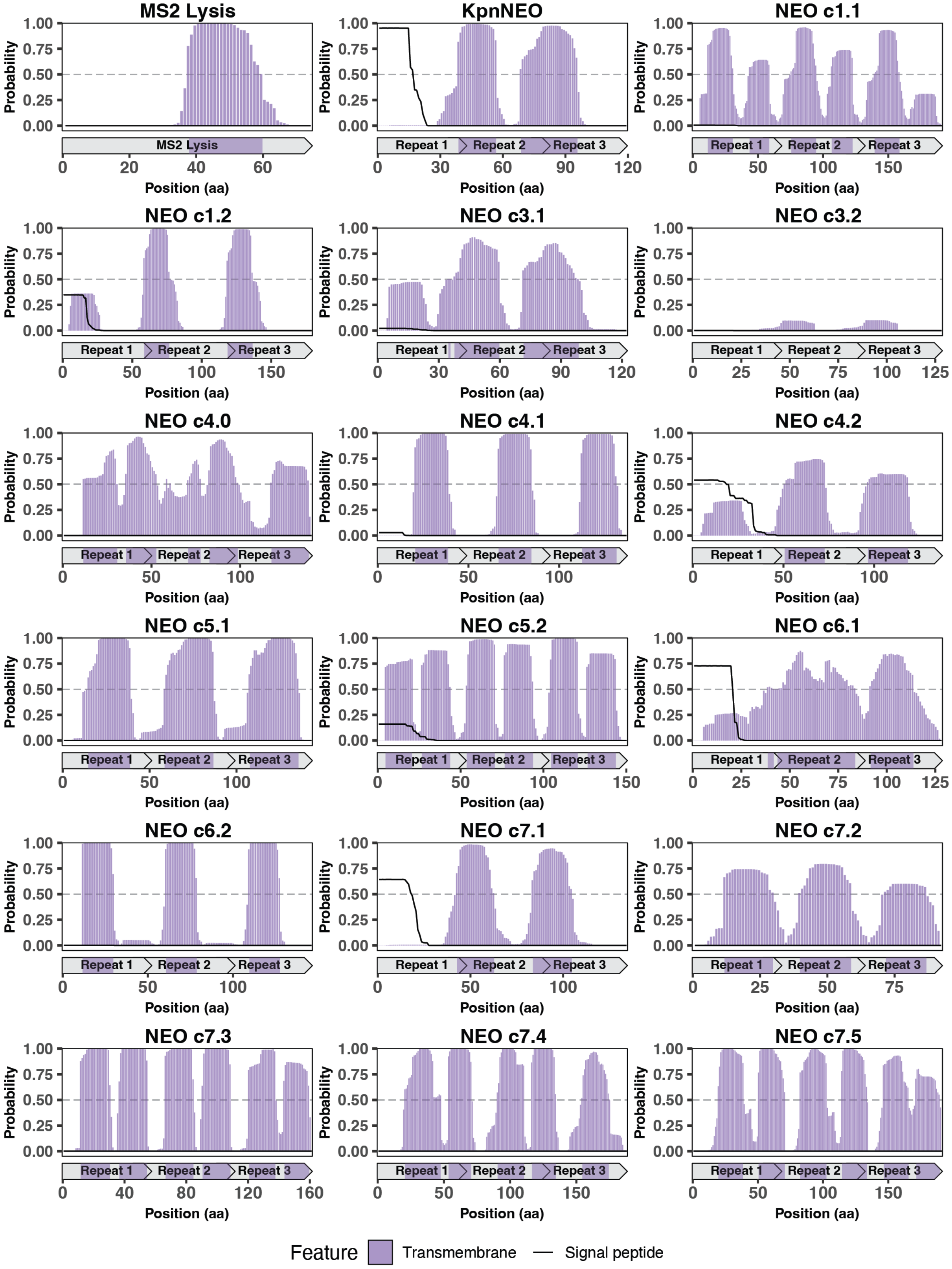

### Supplemental Figure S14 cont’d

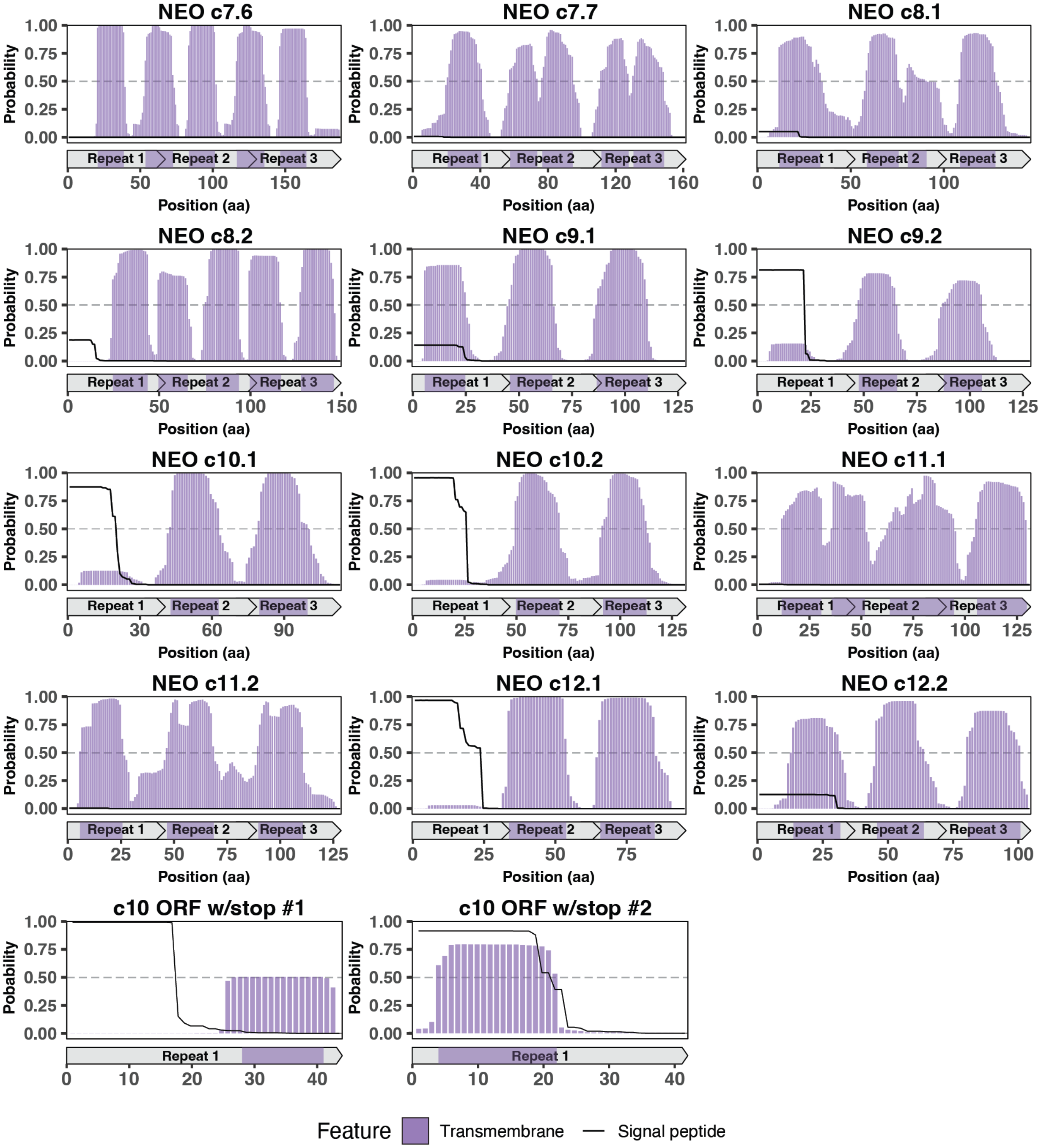


**Supplemental Figure S14. Transmembrane topology of predicted NEO sequences.** Transmembrane (TM) region probabilities are presented as semi-transparent purple bars, and the dashed horizontal line marks the 0.5 probability threshold for TM assignment. Below the probability profile, the gray arrows represent each 3-repeat NEO protein. The Phobius-predicted TM segments are overlaid in semi-transparent purple. For simplicity, only TM predictions are shown for Phobius.

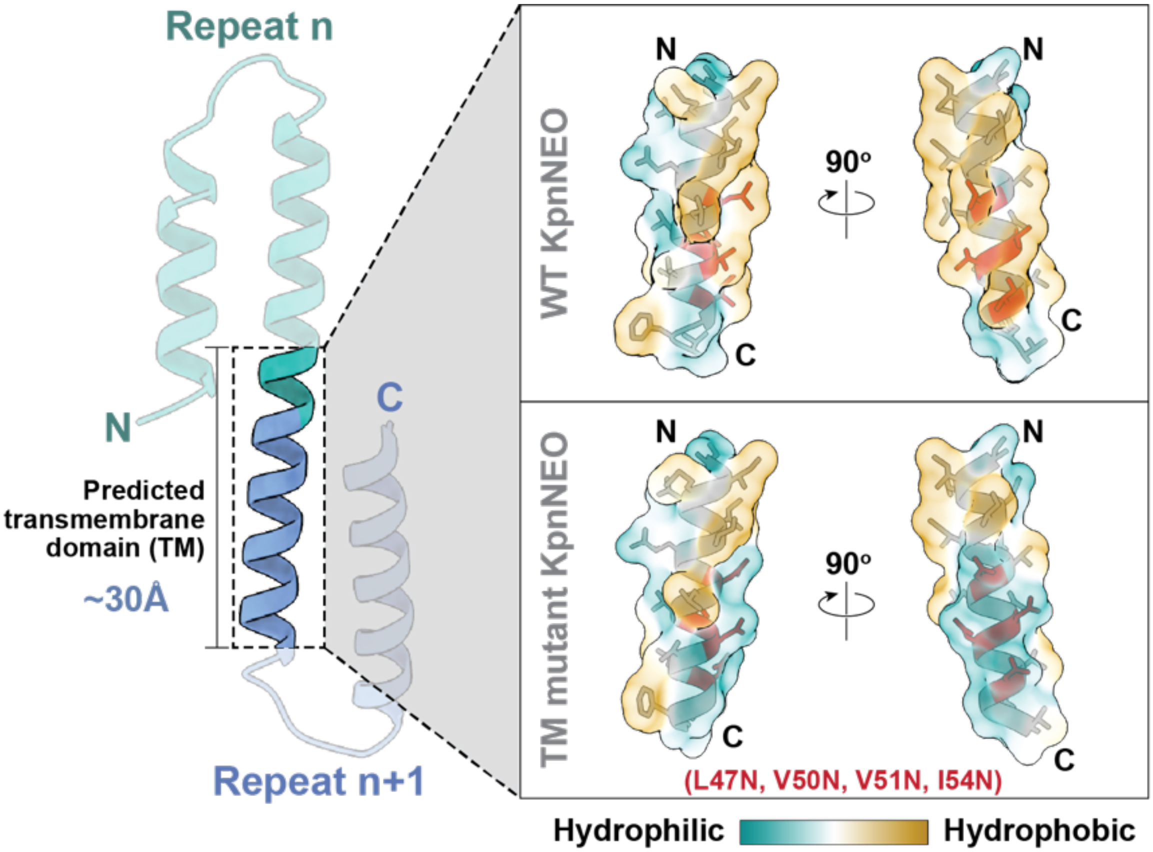


**Supplemental Figure S15.** AlphaFold3 prediction of *Kpn*NEO indicates that NEO repeats consist of α-helices that contain a short (~30 Å) TM domain at the N-terminal boundary, similar to the thickness of a membrane bi-layer (~35-40 Å). Mapping hydrophobicity on the surface reveals a hydrophobic patch corresponding to this TM region. In the TM-mutant variant (L47N, V50N, V51N, I54N), this hydrophobic feature is lost and replaced by a more polar surface, consistent with loss of membrane localization.

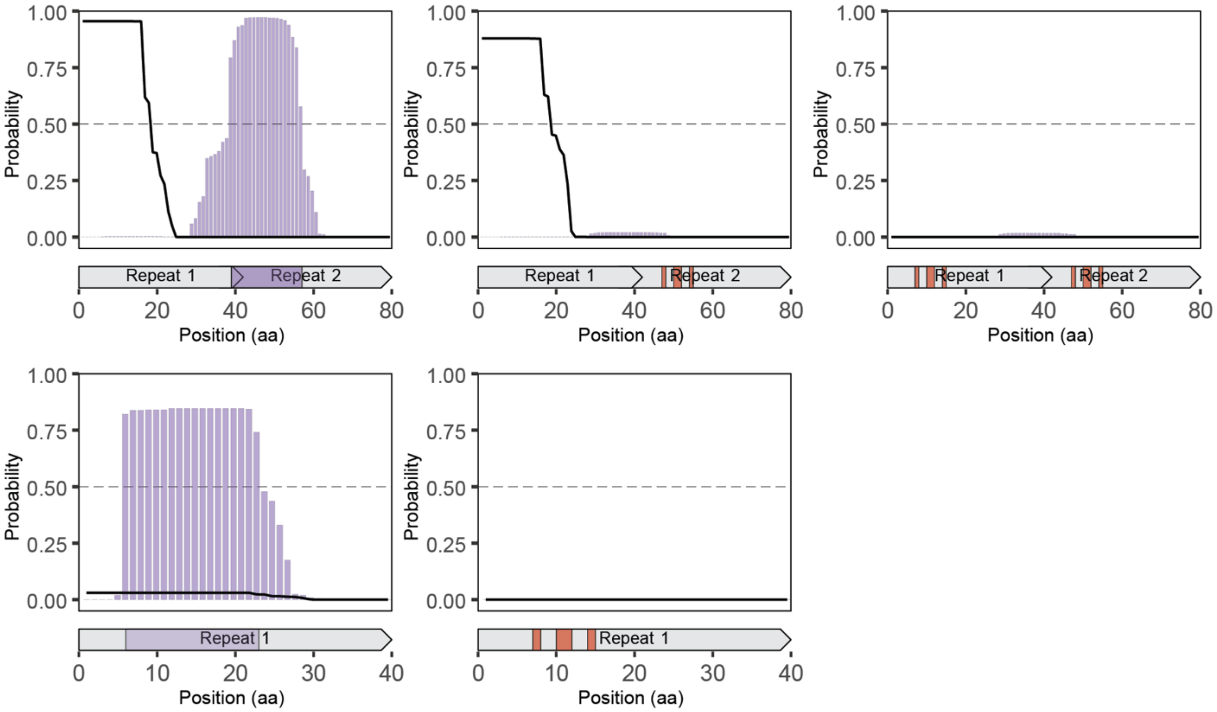


**Supplemental Figure S16. Transmembrane domain prediction for *Kpn*NEO wild-type and TM-mutant constructs.** Probability plots (TM domain as purple bars and signaling peptide as solid black line) from Phobius webserver are shown above linear cartoons of the expressed fusions. Red boxes indicate locations of mutated residues. Top row, two-repeat *Kpn*NEO: the wild-type sequence displays a high-probability TM segment in junction of two repeats, whereas introduction of four polar substitutions within the predicted domain (L47N, V50N, V51N, I54N; middle) markedly depresses TM probability below the 0.5 threshold, and an dual mutant 2-repeat NEO abolishes TM predictions (L7N, V10N, V11N, I14N, L47N, V50N, V51N, I54N). Bottom row, single-repeat *Kpn*NEO: the wild-type peptide again shows a strong TM prediction, which is eliminated in the TM-mutant variant.

### Supplemental Figure S17

**A**

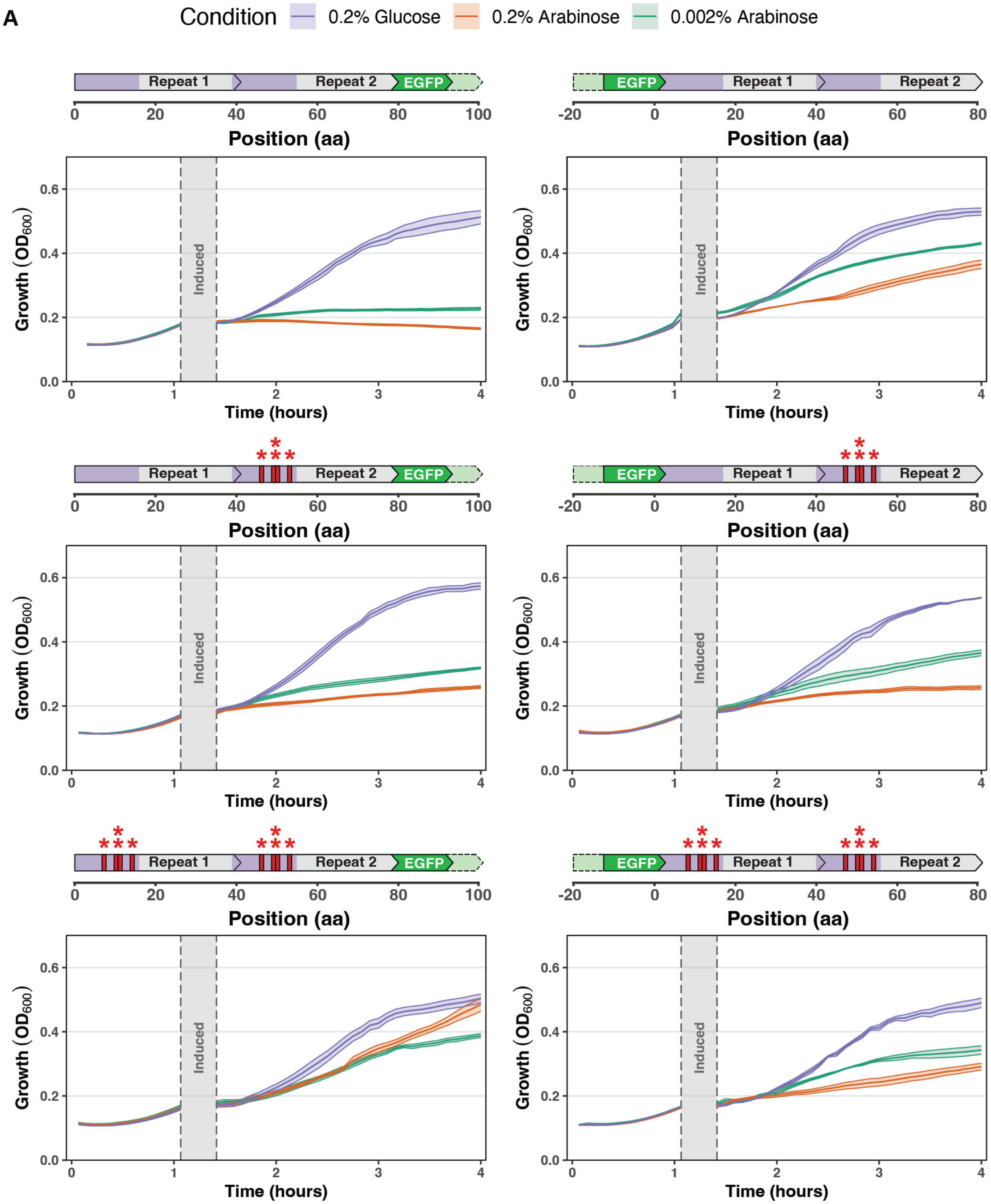

### Supplemental Figure S17 cont’d.

**B**

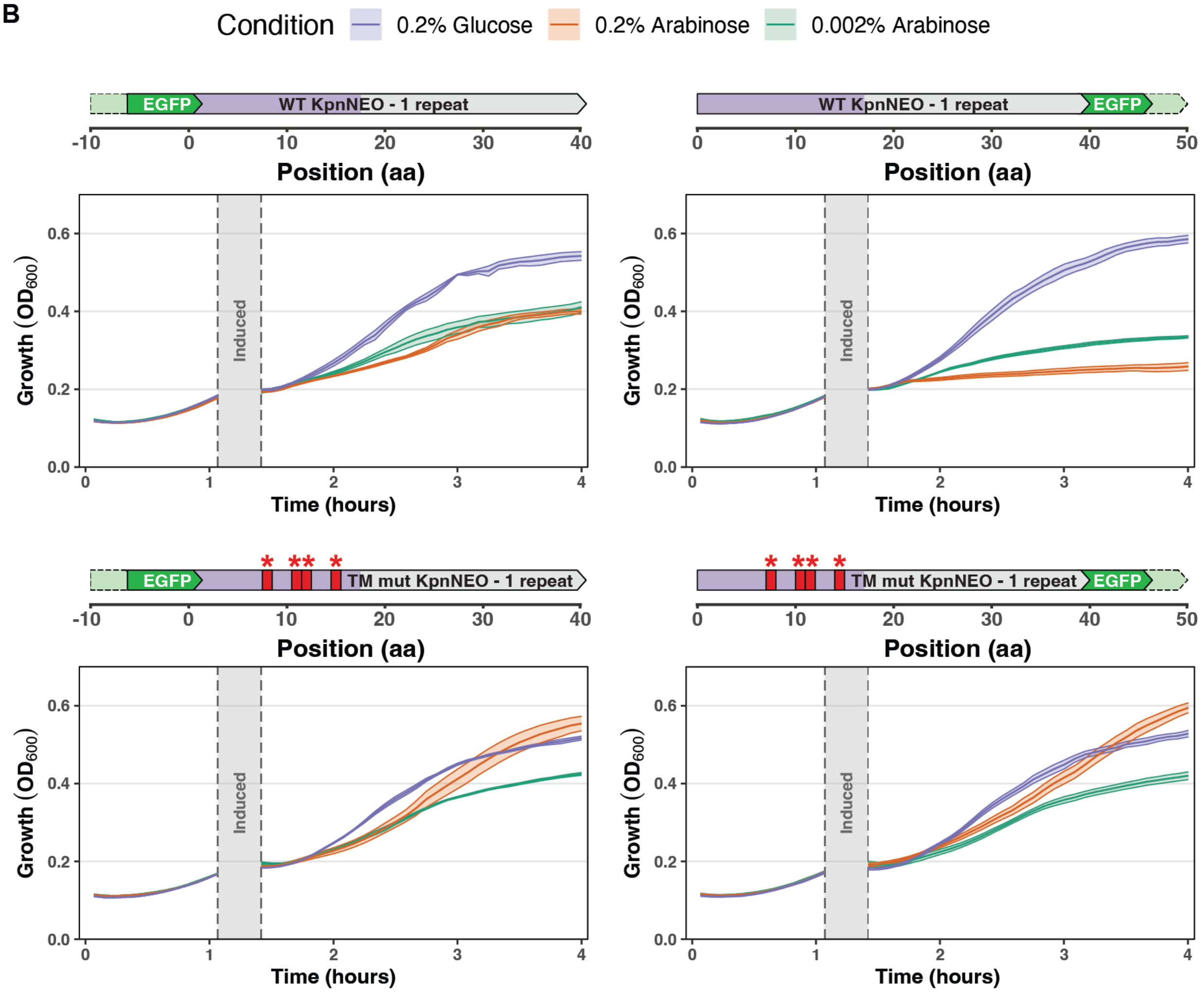


**Supplemental Figure S17. Transmembrane (TM) domain mutations relieve NEO-dependent growth arrest and act independently of EGFP fusion orientation.** **(A)** Two-repeat NEO constructs fused to N- or C-tagged EGFP were assayed for growth arrest under repression (0.2% glucose) or induction (0.2% or 0.02% arabinose). Cartoons above each plot depict construct architecture (purple for TM domains of NEO repeats; green for EGFP); red asterisks mark location of mutated residues within the predicted TM domain. Growth ($OD_{600}$) was monitored after induction (shaded window). Wild-type two-repeat fusions arrest growth upon induction, whereas TM-mutant versions show lower toxicity (n = 6, biological triplicates of technical duplicates). **(B)** Single-repeat *Kpn*NEO fusions with EGFP at the N- or C-terminus (top) and the corresponding TM-mutant variants were tested under the same conditions. Wild-type *Kpn*NEO arrests growth when induced, regardless of EGFP orientation, while TM-mutant fusions retain growth comparable to repressed controls (n = 6, biological triplicates of technical duplicates).

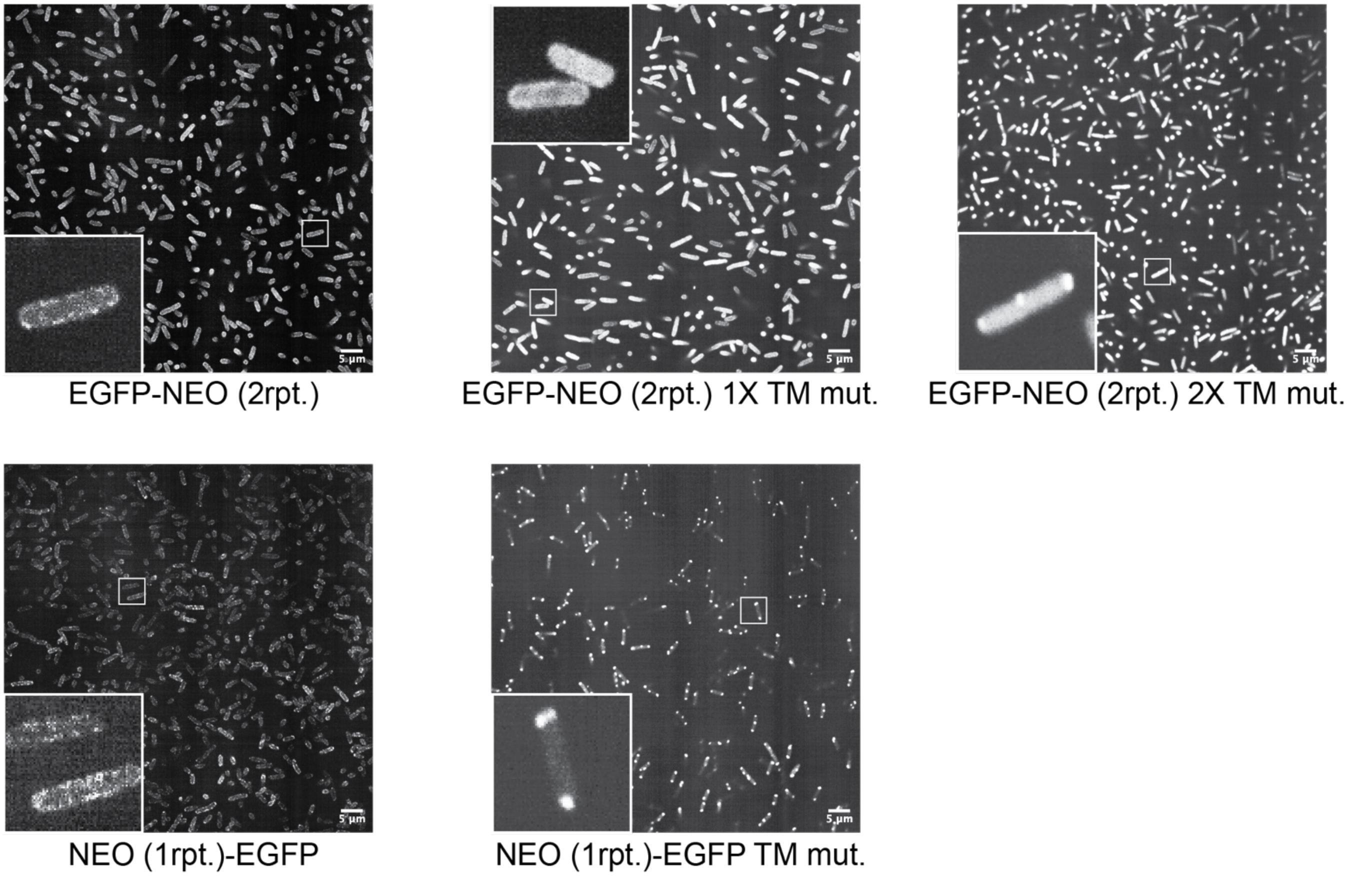


**Supplemental Figure S18. TM-domain mutations disrupt membrane localization of NEO-EGFP fusions.** Fluorescence micrographs of *E. coli* expressing arabinose-inducible *Kpn*NEO-EGFP constructs. Top row: wild-type fusions (left, EGFP-NEO with two repeats; right, single-repeat NEO-EGFP) show bright peripheral fluorescence consistent with inner-membrane localization. Middle and bottom rows: TM-mutant variants carrying substitutions L7N, V10N, V11N, and I14N within the predicted transmembrane domain lose the peripheral signal and display diffuse cytosolic fluorescence with instances of signals in polar-localized inclusion bodies. Images were acquired with identical exposure and settings and processed differentially for display to account for changes in protein expression levels upon Neo expression.

**Supplemental Figure S19.**

**A**

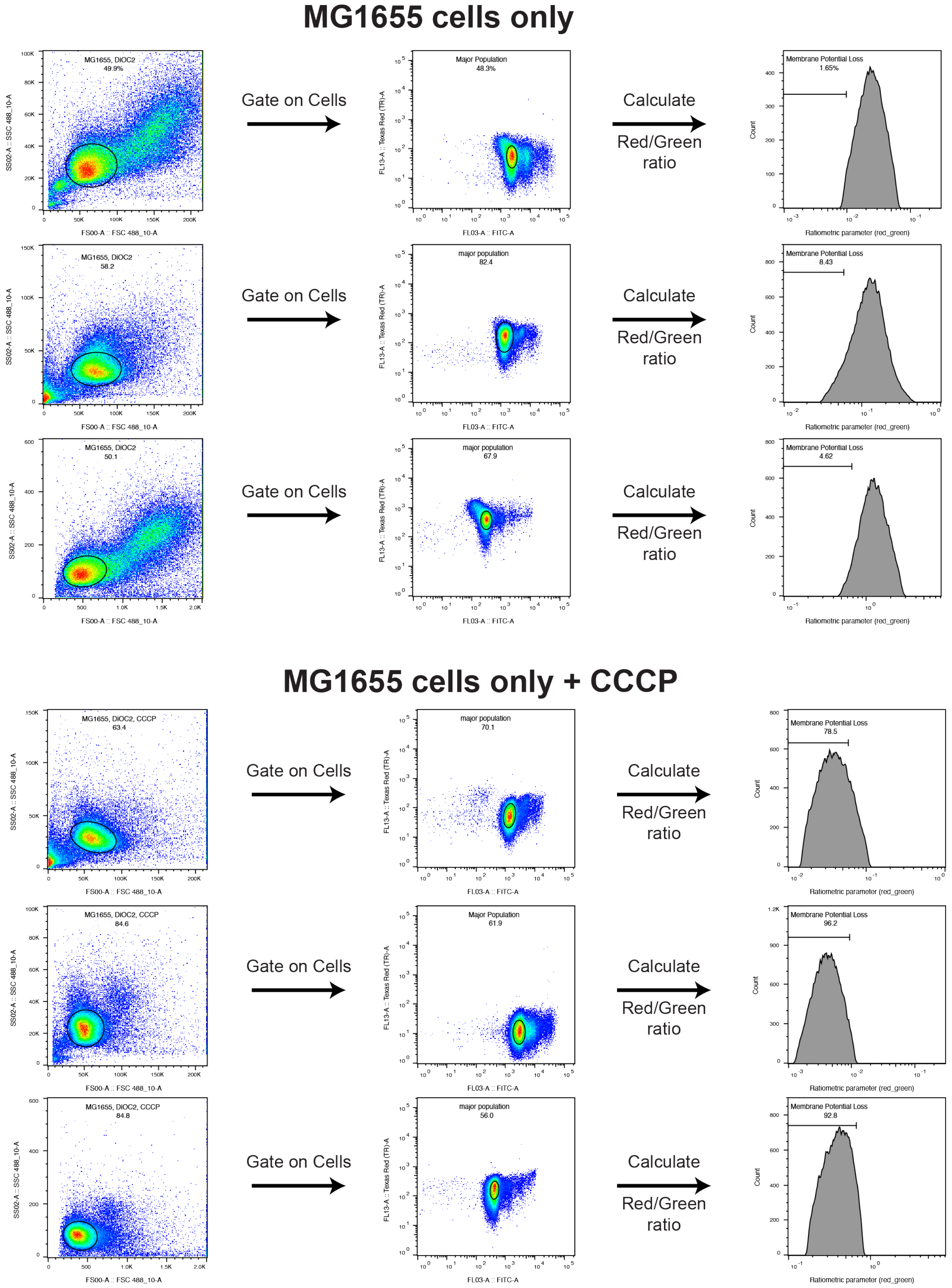

**Supplemental Figure 19 cont’d.**

**B**

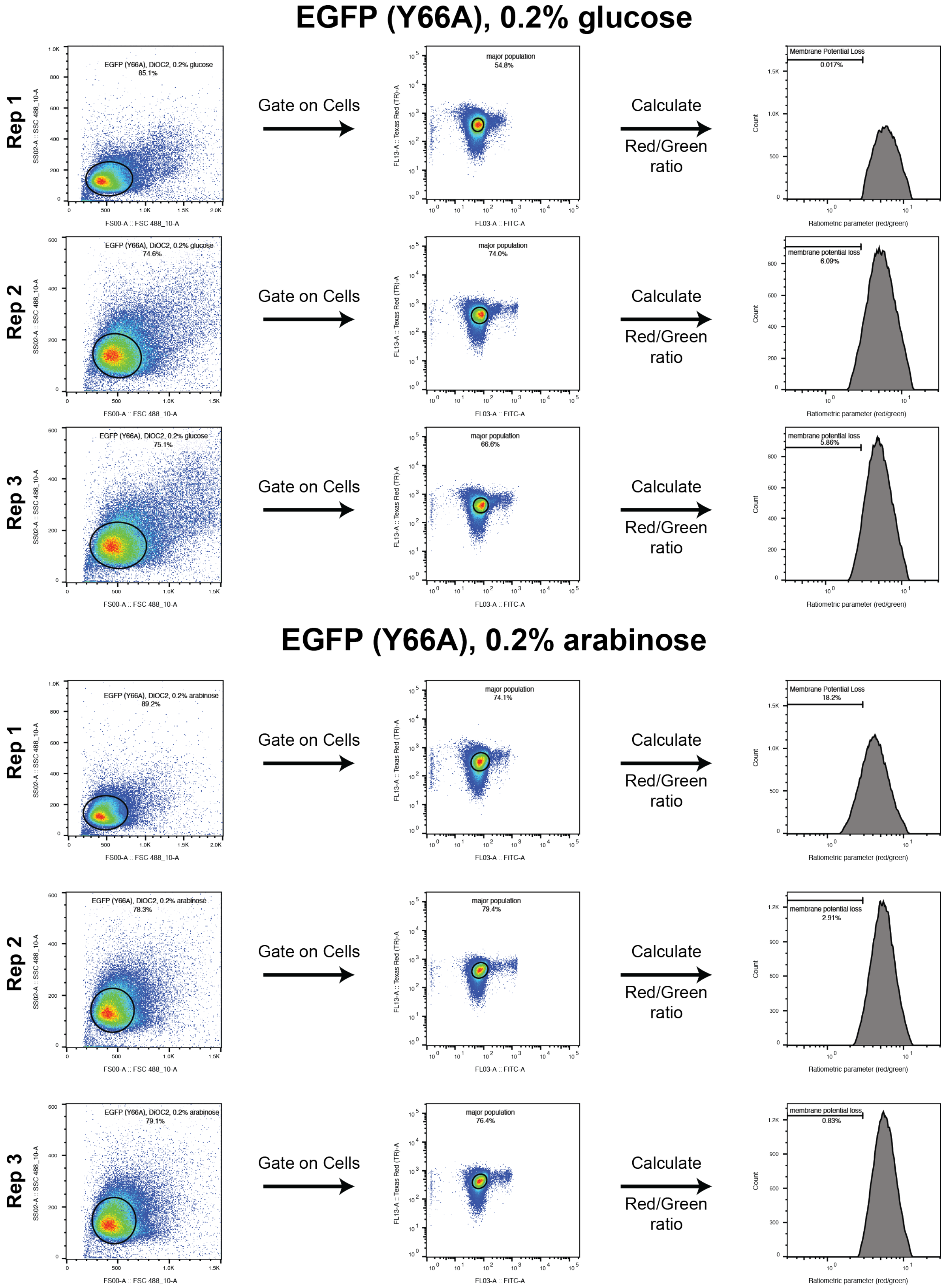

### Supplemental Figure S19 cont’d.

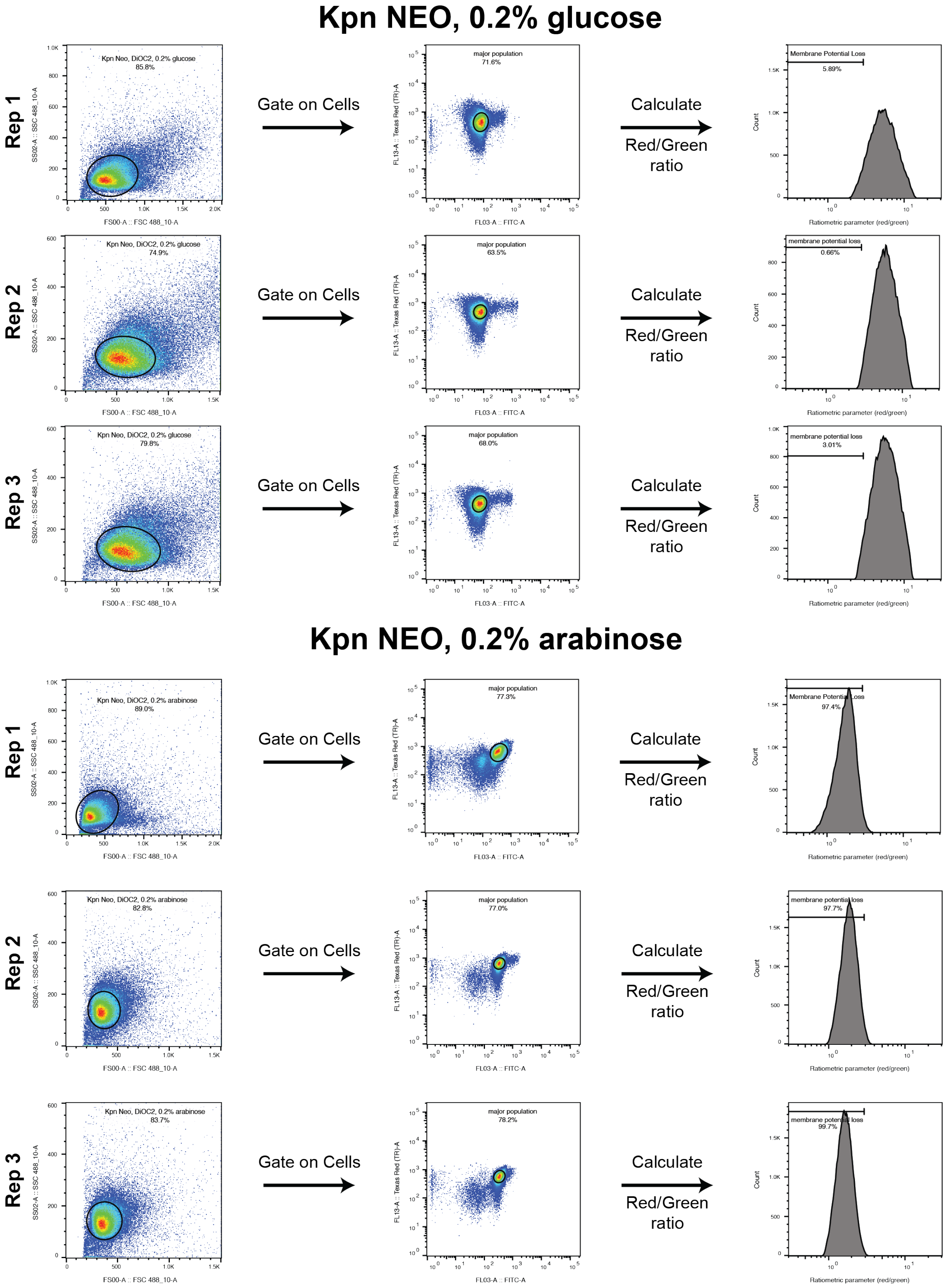

**Supplemental Figure S19 cont’d.**

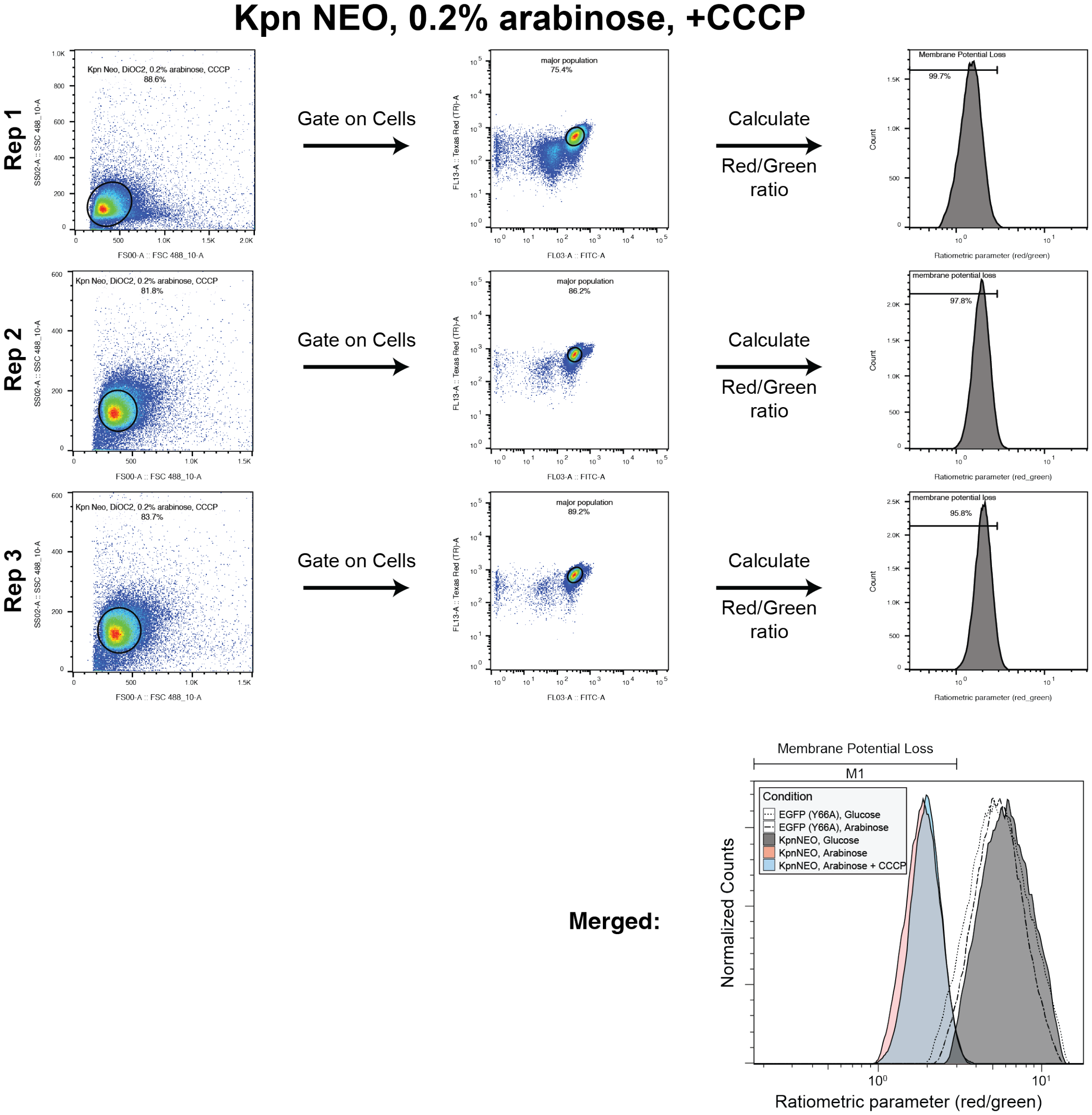


**Supplemental Figure S19. Flow-cytometry for $DiOC_2(3)$-based membrane depolarization assay.** **(A and B)** Cells expressing single-repeat *Kpn*NEO or dEGFP (Y66A) control were analyzed by flow cytometry after staining with $DiOC_2(3)$ (3,3'-Diethyloxacarbocyanine Iodide). Events were first gated on FSC-A vs SSC-A to remove debris, followed by selection of the major population using FITC (green) and Texas Red fluorescence. The $DiOC_2(3)$ fluorescence ratio (Red channel/FITC channel) was quantified. Control dEGFP-expressing cells defined the baseline, and carbonyl cyanide m-chlorophenyl hydrazone (CCCP)-treated cells were used to position a $DiOC_2(3)$-high gate that reflects loss of membrane potential; this gate was then applied unchanged to all samples. The merged plot is an overlay of the various samples from a single experiment of three replicate experiments (rep 1, 2, and 3). The plotted readout (**Figure 4F**) is the percentage of cells in the $DiOC_2(3)$-high gate, allowing direct comparison of depolarization across conditions (glucose-repressed vs arabinose-induced).

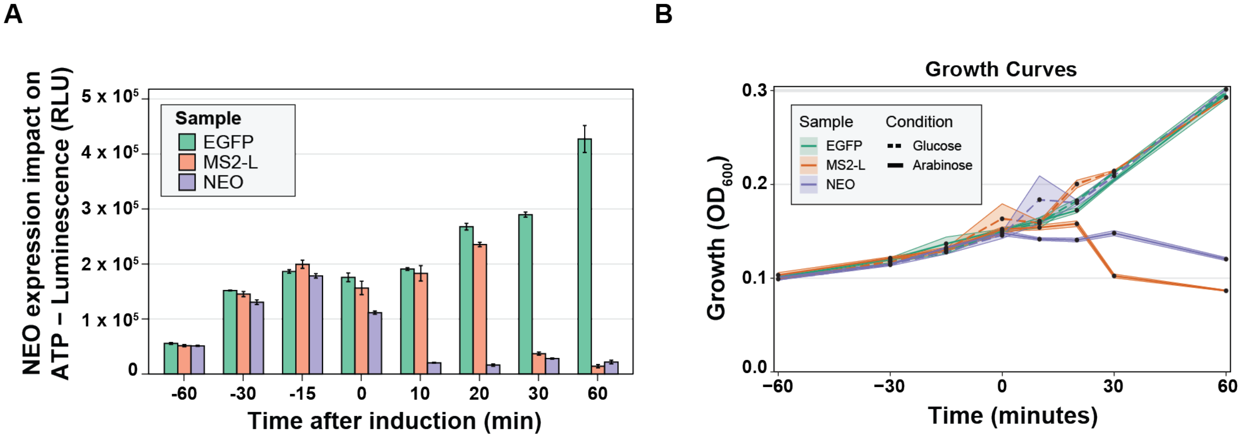


**Supplemental Figure S20. NEO expression depletes ATP and halts growth more rapidly than the MS2 lysis control.** **(A)** Intracellular ATP levels measured by measuring the luciferase luminescence after induction of EGFP (green), MS2-L (orange), or NEO (purple) expression. NEO induction causes a rapid, time-dependent decline in ATP comparable to the pore-forming MS2-L control, whereas EGFP shows minimal change. Bar plots represent biological replicates (n = 3) measured across timepoints (-60 to 60 minutes). Time at 0 represents the induction time. **(B)** Growth curves of cells expressing EGFP, MS2-L, or NEO under glucose-repressed or arabinose-induced conditions used in ATPase assay. Upon induction, NEO expression causes a rapid arrest of growth, whereas MS2-L expression leads to cell lysis. EGFP expression has no detectable effect. Shaded regions indicate standard error of the mean (SEM) from biological replicates (n = 3).

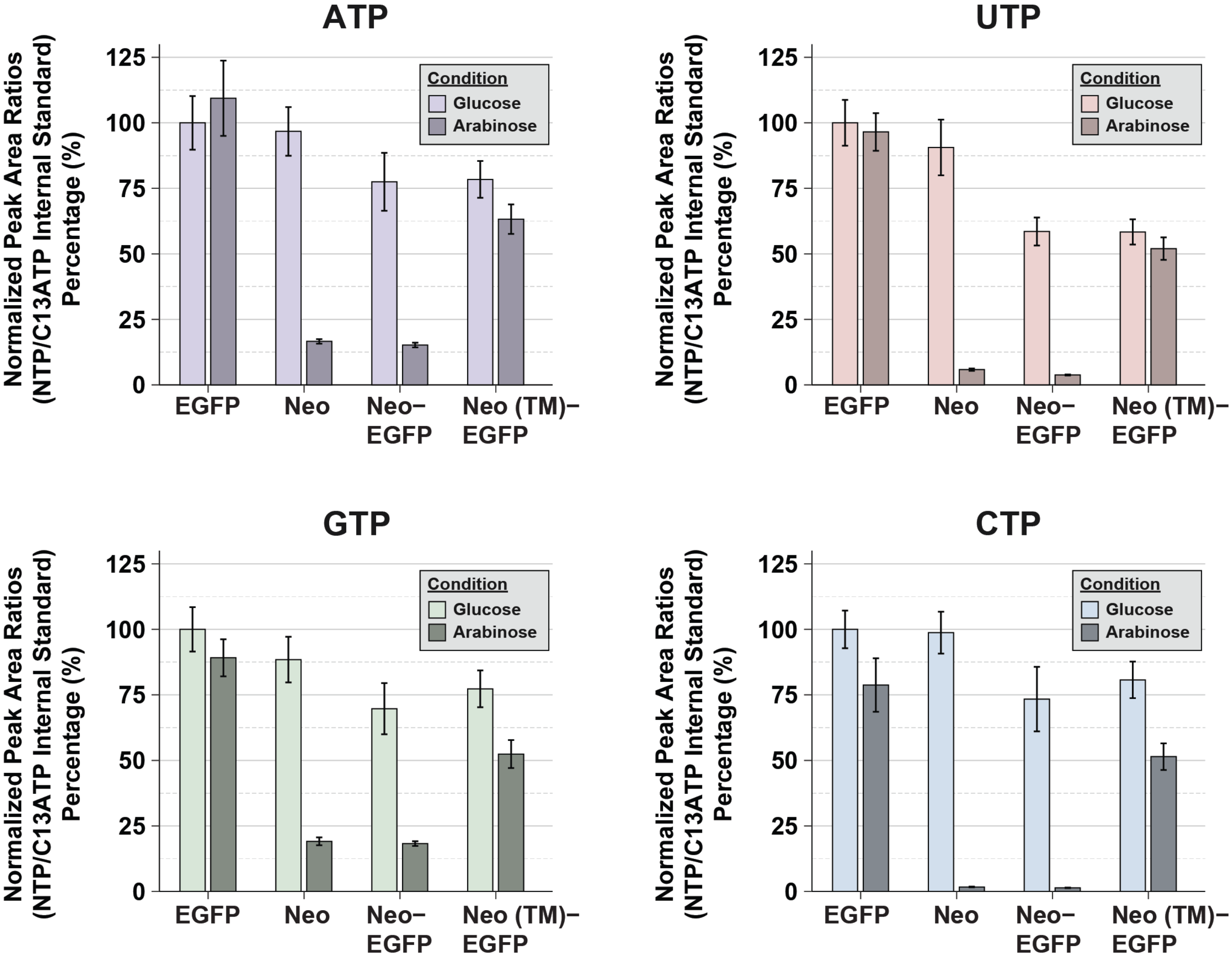


**Supplemental Figure S21. NEO expression causes rapid depletion of intracellular nucleotide triphosphates.** Intracellular ATP, UTP, GTP, and CTP levels were quantified by mass spectrometry in cells expressing EGFP, three-repeat NEO, two-repeat NEO-EGFP, or the transmembrane-disrupting two-repeat NEO(TM)-EGFP variant under glucose-repressed or arabinose-induced conditions. Peak areas were normalized to the $^{13}C$-ATP internal standard and expressed relative to the glucose-repressed EGFP control. Arabinose induction of three-repeat NEO and two-repeat NEO-EGFP caused substantial depletion of all four nucleotide triphosphates, whereas EGFP expression had little effect. The TM-disrupting mutations partially preserved nucleotide levels, supporting a requirement for the predicted transmembrane domain in NEO-mediated nucleotide depletion.

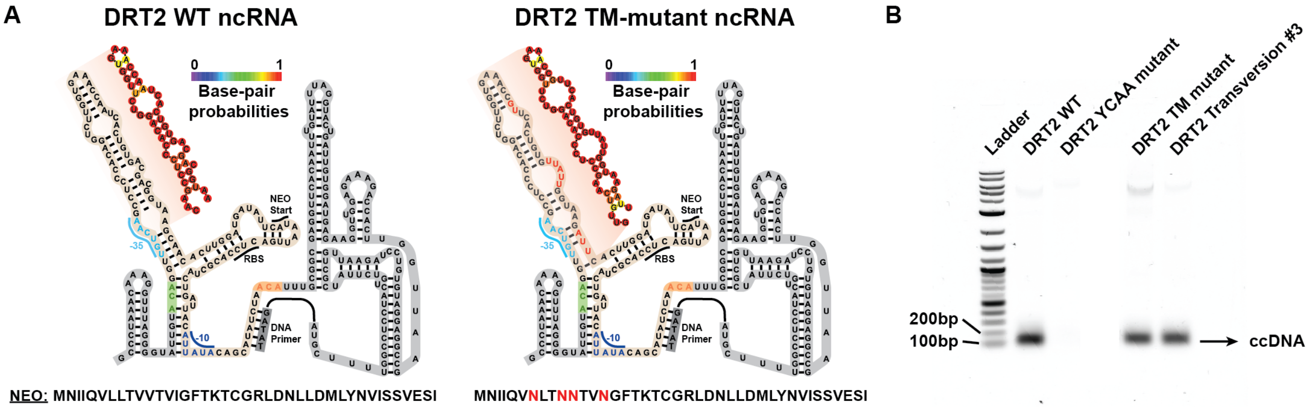


**Supplemental Figure S22. NEO concatemerization and the transmembrane region contribute to native KpnDRT2-mediated phage defense.** **(A)** Predicted secondary structures of the wild-type KpnDRT2 ncRNA, and the NEO transmembrane-region mutant. The TM mutant preserves the neoRNA secondary structure while introducing the indicated amino acid substitutions within the predicted transmembrane region. Nucleotide substitutions are highlighted in red. Base-pairing probabilities, the -35 and -10 promoter elements, ribosome-binding site, NEO start codon, and DNA primer-binding region are indicated. Predicted NEO protein sequences are shown below each structure. **(B)** PCR detection of DRT2-derived concatemeric cDNA (ccDNA) from the indicated strains. ccDNA was detected for wild-type DRT2, the TM mutant, and transversion mutant #3, but not for the YCAA mutant, indicating that the reduced defense of the TM mutant was not caused by loss of reverse transcription or ccDNA synthesis.
