## Supplementary figures and images for "RNA-templated gene synthesis converges on membrane depolarization for antiviral defense"

### pca_plot.tif

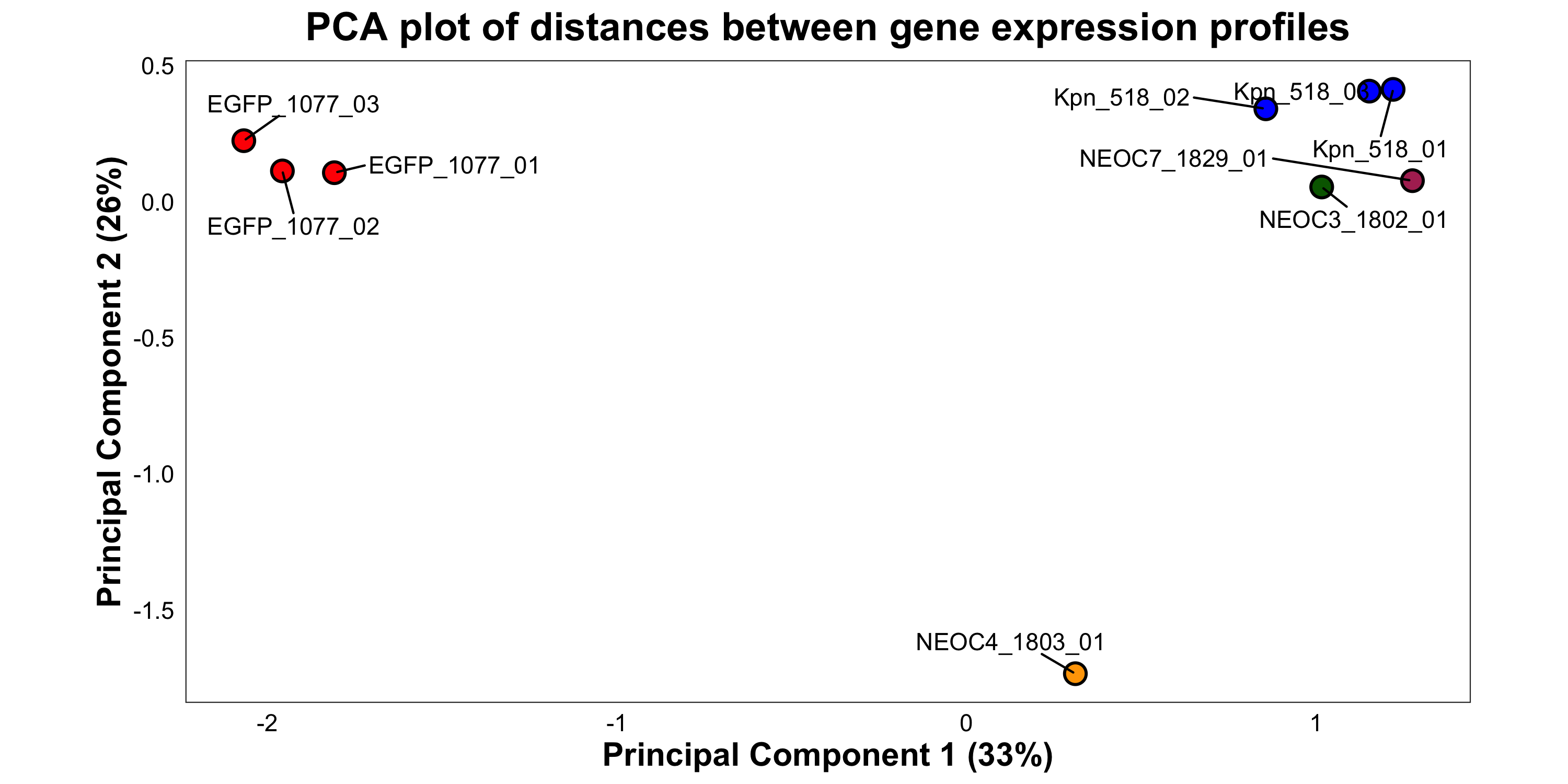
